# Genomics of heifer pregnancy, days to conception, and days open in Red Angus heifers

**DOI:** 10.64898/2026.12.09.772639

**Authors:** Esdras Tuyishimire, Troy N. Rowan, Elizabeth G. King, Jared Decker

## Abstract

**Background:** Although genetic predictions of reproductive traits have historically been lacking in beef industry, fertility traits significantly affect profitability of producers. Genetic predictions of fertility traits can be less accurate due to scarce records and the traits’ low heritability. Some breed associations have become more conscientious about collecting reproductive data; however, quantitative measures rather than more difficult binary measures, are still needed. Heifer Pregnancy–the ability of a heifer to conceive by the end of the breeding season and remain pregnant; Days Open–days of breeding season a heifer remained open; and Days to Conception–the number of days it took to become pregnant, are easy to measure fertility traits with enough information to make genetic improvement of reproduction in the beef industry. The current study aims to find the genetic relationship among the three traits in 18,039 Red Angus heifers, to create genomic predictions, and to identify DNA markers tagging genes influencing these traits.

**Results:** Heritability estimates were low ranging from 0.119 to 0.131, 0.10 to 0.102, and 0.0749 to 0.112 for Heifer Pregnancy, Days Open, and Days to Conception, respectively. Heifer Pregnancy and Days Open were strongly correlated (r_g_ = - 0.61 and 0.85 from a linear model and a liability scale model, respectively). Days to Conception model resulted in higher model accuracy than other traits. However, Days Open provided the largest estimated breeding value reliabilities. The de-regressed estimated breeding value genome-wide association yielded 185 significant SNPs at the cutoff of 5% FDR for Heifer Pregnancy, while there were no significant SNPs for Days Open and Days to Conception. This study found 109 genes from de-regressed GWAS to be associated with heifer pregnancy in which some of those influence body mass index and hip growth, however *BSCL2*, *ABCG2*, and *GRID2* genes likely have a direct influence on fertility.

**Conclusion:** The present study confirms the low heritability status of fertility traits and shows the potential of genetic selection based on the obtained accuracies. The identified genes will pave the way for future studies of fertility traits.

## Background

Despite the previously reported data scarcity and low heritability status of reproductive traits that hinder the genetic progress in beef cattle (1–3), these traits obviously have a pivotal role in the profitability of the beef industry. Mercadante et al. 2020 predicted a loss of $21 billion of revenue due to the failure to produce a live calf at weaning and the cost of breeding (4). Morrey and Biase predicted that the beef industry would lose over $210 million due to late breeding of heifers (5) as it is phenotypically related to cows’ continued reproductive success. Given these losses, improved genetic prediction of reproductive traits is essential. Previous studies have found reproductive problems associated with management, environment, physiology, and genetics (6–9). Some of those, mostly management (for instance nutritional content, the use of artificial insemination and estrus synchronization, and the selection on calving ease that reduces the likelihood of dystocia) have been addressed; consequently, there has been improvement in reproductive performance in beef cattle. However, the genetic portion of reproductive traits is not fully understood. In the past, researchers concluded, based on heritability estimates of fertility traits, that genetic improvement was almost impossible for reproductive traits. However, large genetic variances make genetic improvement feasible (10,11). Further, many of the practices that lead to success in improving other traits, such as the use of quantitative measures which have variation within contemporary groups and the use of multiple-trait prediction models have not been applied to reproductive traits.

Many studies have estimated genetic parameters of fertility traits. But, very few incorporated genomic data and additionally had small sample sizes. Cammack et al. reviewed most of the studies performed using only pedigree information (9), and most of those studies resulted in low heritability as expected for fertility traits (12–15). The reduced cost of genome sequencing and SNP array development (16) helped scientists collect genotypic information and analyze some reproductive traits at the genomic level. Studies have used genomic information to estimate *Bos taurus* beef reproductive traits heritability and find the associated single nucleotide polymorphism (SNP) and candidate genes (17–21). Nevertheless, the sample size and the number of SNPs in those studies were small. Reproductive traits are polygenic and require a significant sample size and high-density markers (18) to find SNPs in strong linkage disequilibrium with the genes and causal variants that have an impact on the traits. Further, reproductive traits are often predicted with single trait models, rather than more accurate multi-trait models. Evans et al. 1999 found that the accuracy of heifer pregnancy would increase when analyzed with scrotal circumference (12). Also, Toghiani indicated that multi-trait genomic evaluation would elaborate on the accuracy of selection of fertility traits when both quantitative and discrete variables are analyzed jointly (18).

Not only is a large dataset needed to make accurate predictions of reproductive traits, but high-quality phenotypes that are aligned with genotypes are also required (7). Imputation allows inferring from low to high marker density with a large reference population of genotyped animals, which increases the ability to detect variants associated with the phenotype (22,23). This study aims to use high-density markers to find genes influencing fertility traits. Heifer Pregnancy– the ability for a heifer to conceive by the end of the breeding season and remain pregnant, Days Open – days of a breeding season a heifer remained open; and Days to Conception – numbers of days it took for a heifer to get pregnant, are promising, easy to measure fertility traits. We hypothesize that these traits have sufficient information to improve the genetic prediction of reproduction in beef cattle, especially when analyzed jointly.

In the current study, there are three main objectives:

(1) To estimate the variance components and the genetic correlations of Heifer Pregnancy, Days Open, and Days to Conception using three software suites by fitting linear and threshold models
(2) To estimate the accuracy of genomic prediction for each trait
(3) To identify DNA markers associated with the observed phenotypes of the traits.

## Methods

### Phenotypes and data quality control

The Red Angus Association of America provided phenotypes, genotypes, and pedigree records. Information was provided for 4,097 genotyped heifers with heifer pregnancy records, as well as 13,942 heifers that were in the same contemporary groups as the genotyped heifers. The full phenotype dataset had 18,485 individuals born between 1988 to 2018. Heifer pregnancy, start and end dates of the breeding season, contemporary group, calf birthdate, and sex were recorded. Contemporary groups were defined by farm, calving season, and birth year. Heifer Pregnancy was recorded as 1 for pregnant and 0 for non-pregnant. In contrast, Days Open and Days to Conception were calculated as continuous variables. Both Days Open and Days to Conception were calculated based on the mean gestation length of 283 days, as reported in (24). Thus, Days to Conception was expressed as the difference in calf birth date, conception length, and the start of the breeding season.

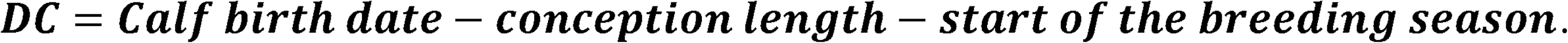

Heifers that did not conceive did not have a Days to Conception record (missing observation). The same equation was used to calculate Days Open, but heifers who did not become pregnant by the end of the breeding season were assigned the breeding season length as their Days Open value. The breeding season length was calculated as the difference between the end and the start of the breeding season. Supplementary Figure 1 indicates the distribution of quantitative variables before quality control.

Quality control of the phenotype data was done using various filters. All individuals who were 300 days old or younger at the start of the breeding season were removed from the data. Heifers whose Days Open records were more than 365 or less than -30 days were removed from the dataset. Days to Conception and Days Open were considered missing for heifers with more than 250 or less than -21 days for Days to Conception based on the data distribution (Supplementary Figure 1); however, those heifers were still analyzed for Heifer Pregnancy. Heifers are typically bred at 15 months of age (25–28); thus, 300 days of age was set as the minimum age and 550 days of age as the maximum age (Figure 1 shows the minimum and maximum age, as well as the cutoff levels for Days Open and Days to Conception, Supplementary Figure 2 shows age and season length after quality control). While some of the tools used during this study consider -9 as missing, Days to Conception and Days Open with -9 days were assigned -9.1 days to avoid that problem.

**Figure 1.**
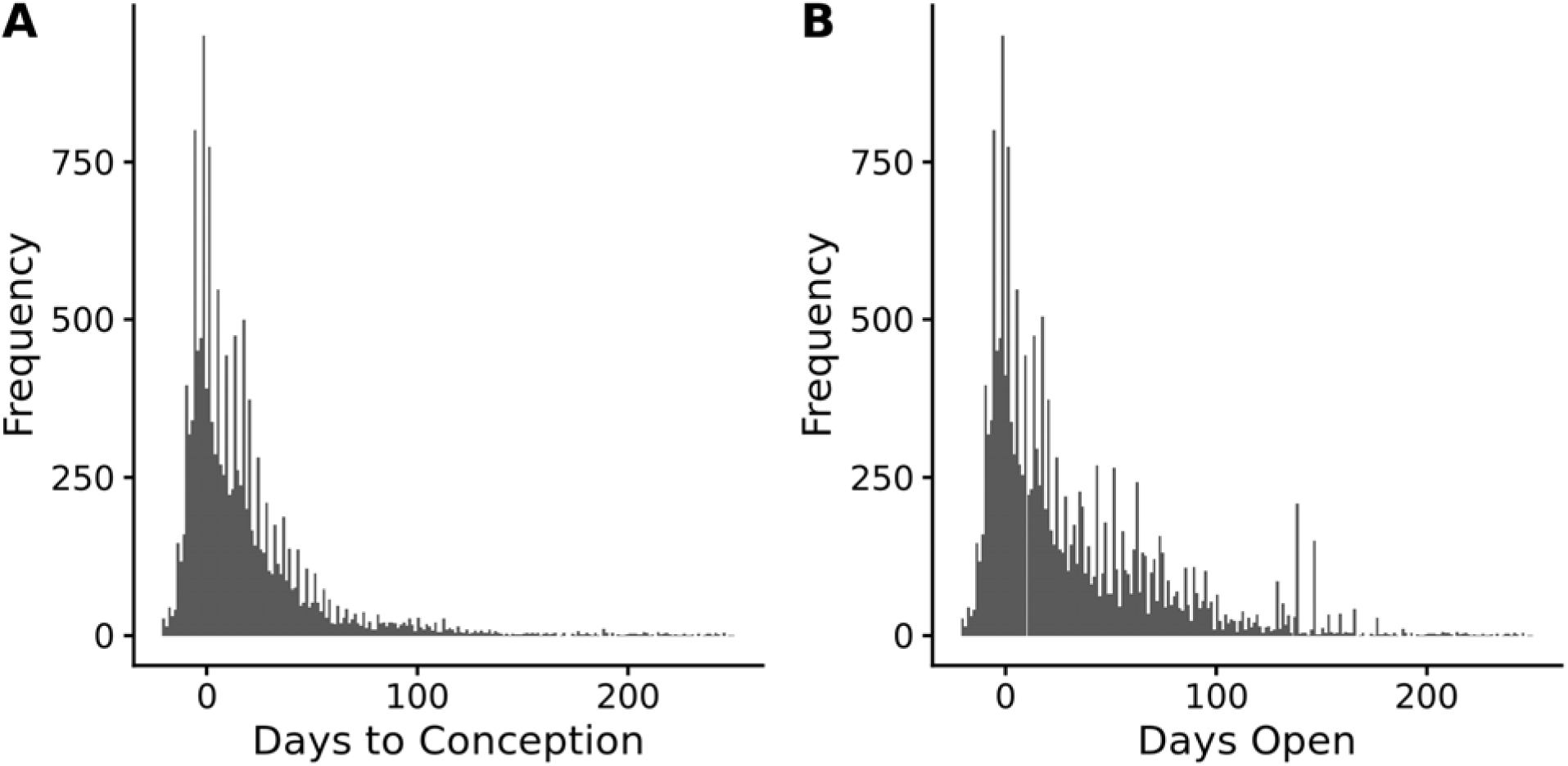
Distribution of (A) Days Open and (B) Days to Conception after data filtering. Most heifers were pregnant by 100 days, while very few heifers went beyond that (Days to Conception histogram, A). Days open includes heifers who reached the end of the breeding season without becoming pregnant, and most of those heifers are between 40 days and 150 days (Days Open histogram, B), indicating that most of the herds followed 90 days of breeding season length.

After data quality control, 18,039 individuals remained for the analysis; summary table of the data is represented in Table 1.

**Table 1.**
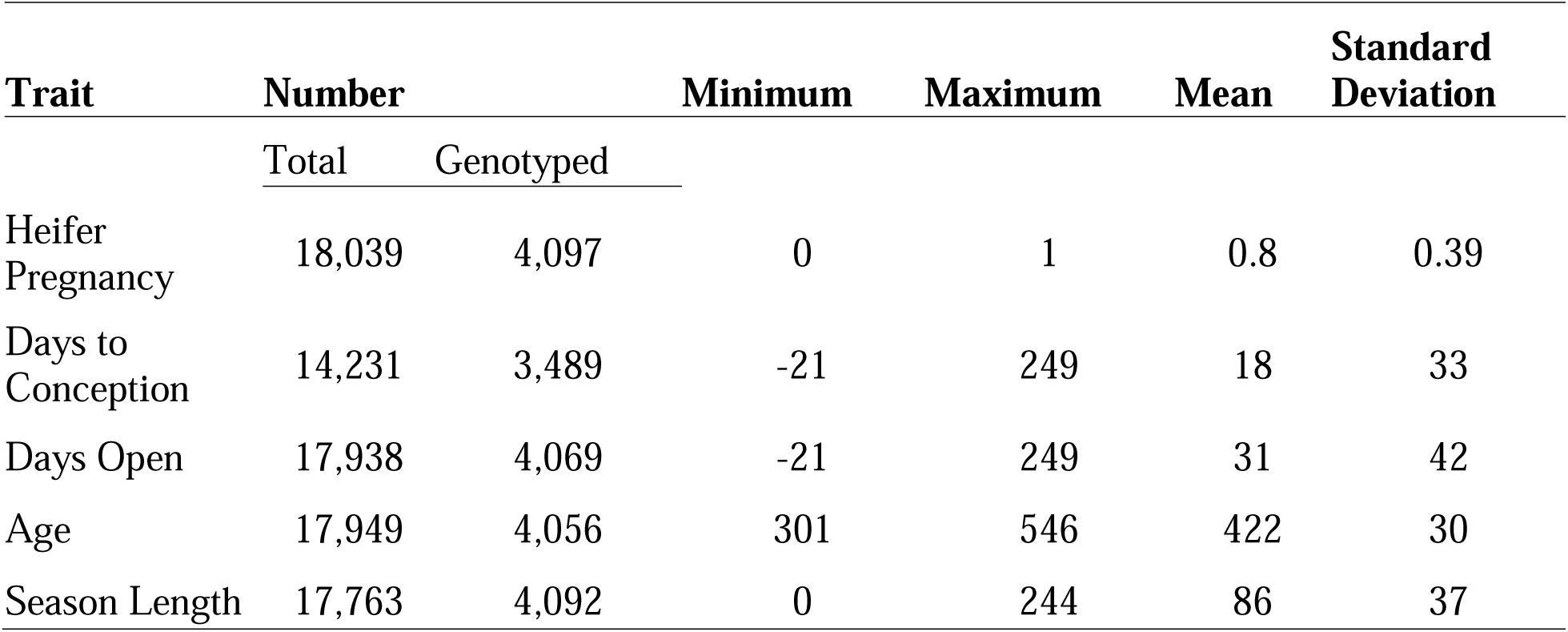
Summary statistics for Heifer Pregnancy, Days to Conception, Days Open, Heifer’s Age (in days), and Season Length (in days).

| **Trait** | **Number** |  | **Minimum** | **Maximum** | **Mean** | **Standard Deviation** |
|  | Total | Genotyped |  |  |  |  |
|---|---|---|---|---|---|---|
| Heifer Pregnancy | 18,039 | 4,097 | 0 | 1 | 0.8 | 0.39 |
| Days to Conception | 14,231 | 3,489 | -21 | 249 | 18 | 33 |
| Days Open | 17,938 | 4,069 | -21 | 249 | 31 | 42 |
| Age | 17,949 | 4,056 | 301 | 546 | 422 | 30 |
| Season Length | 17,763 | 4,092 | 0 | 244 | 86 | 37 |

### Genotypes

The genotypic information on the individuals used in this study came from the Red Angus Association of America. The ARS-UCD1.2 bovine reference genome was used to assign SNP positions (29). Heifers were genotyped using a variety of arrays used for genomic-enhanced EPDs. The genotypes passed through the University of Missouri multibreed imputation pipeline described by Rowan et al. (23). Rowan et al. performed quality control on autosomal variants using PLINK software (30) and removed individuals and variants with less than 90% call rate (23). Among the Red Angus, 811,679 SNPs were included in the imputed data. Apart from the initial quality control done during imputation, SNPs with MAF < 0.01 were removed from this study.

### Variance components estimation, and genome-wide association (GWAS) with Genome-wide Complex Trait Analysis (GCTA)

The GCTA software (v1.93.3beta2) was used to estimate the variance components of Heifer Pregnancy (binary), Days Open, and Days to Conception. Both univariate and bivariate linear mixed model analyses were performed for variance estimation. Only genotyped heifers (n = 4,097) were analyzed with GCTA (31). Each model fit the contemporary group and Genomic Relationship Matrix (GRM) to have a random effect. Contemporary group was fit as random due to the many contemporary groups with a small number of animals (32). In these models, heifer’s age and breeding season length were fit as fixed effects (Equation.1). The genomic relationship matrix (GRM) was calculated using autosomal SNPs, while the variance components were calculated by genome-based restricted maximum likelihood using the average information algorithm (31). The mathematical representation of the univariate model to estimate variance and heritability is in Equation.1. Furthermore, the estimated breeding values were calculated using the same equation. The heifer pregnancy heritability was adjusted on the liability scale considering the prevalence of 81.3% (The value obtained as the pregnancy rate among 18,039 heifers).

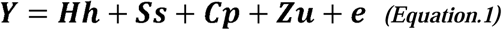

Where ***Y*** is a vector of the phenotype of interest (can take the values of Heifer Pregnancy, Days Open, or Days to Conception)

***h*** is the vector of heifer’s age fixed effect

***s*** is the vector of season length fixed effect

***p*** is the random effect of the contemporary group with *p ∼N(*0*, Iσ^2^_cg_)*

***u*** is the random additive genetic effect with *u ∼N(*0*, Aσ^2^_u_)*

***e*** is the random residual effect with *e ∼N(*0*, Iσ^2^_e_)*

***H***, ***S***, ***C***, and ***Z*** are the incidence matrices relating traits observation in **Y** to the vectors ***h, s, p***, and ***u***, respectively.

***A*** and ***I*** being genetic relationship and identity matrices, respectively, among the individuals.

Only Heifer Pregnancy and Days Open were used for the bivariate model since there was no record of Days to Conception for non-pregnant heifers. Also, Days Open and Days to Conception are highly correlated; thus, there was no need to fit them together. Equation 2 represents the bivariate model for genetic correlation between Heifer Pregnancy and Days Open.

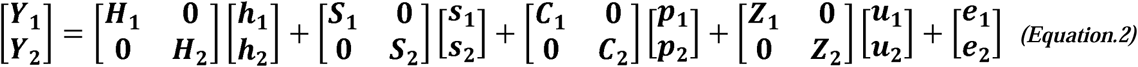

All letters are as described in the first equation. In contrast, numbers 1 and 2 in the second equation represent heifer pregnancy and days open, respectively.

The random genetic effects 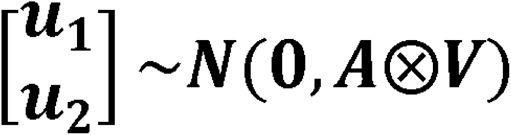 in which 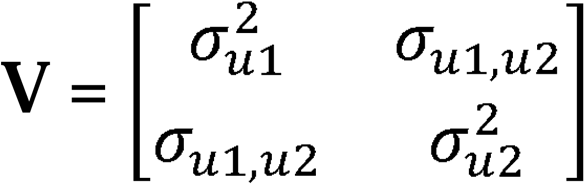

**V** being the genetic variance-covariance matrix, *σ^2^_u1_* is the genetic variance for Heifer Pregnancy, *σ^2^_u2_* is the genetic variance for Days Open, and *σ_u1,u2_* is the genetic covariance of Heifer Pregnancy and Days Open.

Also, the random contemporary group effect 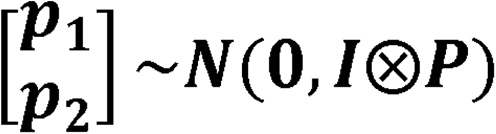 in which 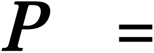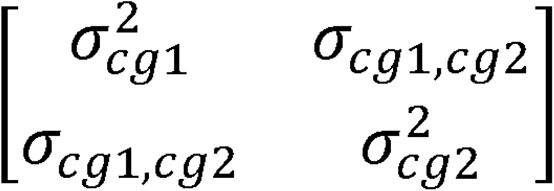

***P*** is the contemporary group variance-covariance matrix; *σ^2^_cg1_* is the contemporary group variance for Heifer Pregnancy; *σ^2^_cg2_* is the contemporary group variance for Days Open, and *σ_cg1,cg2_* is the contemporary group covariance of Heifer Pregnancy and Days Open.

Finally, the random residuals effect 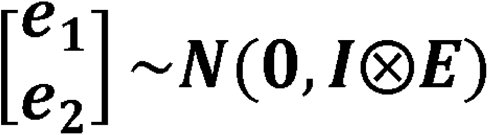 in which 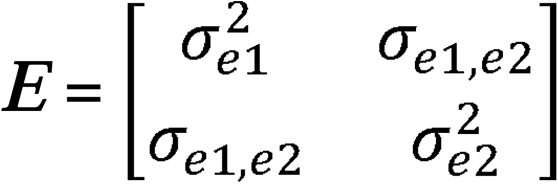

***E*** is the residual variance-covariance matrix, *σ^2^_e1_* is the residual variance for Heifer Pregnancy, *σ^2^_e2_* is the residual variance for Days Open, and *σ_e1,e2_* is the residual covariance of Heifer Pregnancy and Days Open.

The estimation of proportion variance explained by all SNPs, the heritability, was calculated as 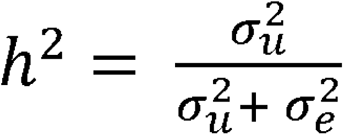

where h^2^ is the heritability, *σ^2^_u_* is the genetic variance for a given trait, and *σ^2^_e_* is the residual variance.

The genetic correlation (r_g_) was obtained as 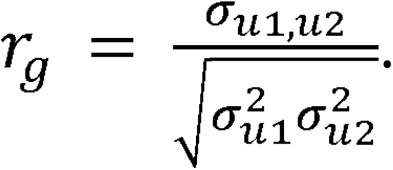

The ‘-mlma’ option within GCTA was used to perform univariate GWAS for Heifer Pregnancy, Days Open, and Days to Conception, using the same univariate model described for genomic REML analysis, except each SNP is independently fit as a fixed effect.

### Analysis with Genome-wide Efficient Mixed-Model Association (GEMMA) using pre-corrected phenotypes

GEMMA (version .95alpha) was also used for genome-wide association analysis, due to the ability of GEMMA to use linear mixed models to control the population structure and relatedness (33) coupled with increased statistical power from multi-trait models (34). However, there had been previously difficulty getting GEMMA to run with large numbers of fixed effects. Consequently, the analyses in GEMMA were performed using pre-corrected phenotypes from GCTA. The adjusted phenotypes were the sum of individual estimated breeding values and corresponding residual. Because the phenotypes were pre-corrected, the model fit in GEMMA contained the phenotypes and genomic relationship matrix, and its mathematical representation is as follows:

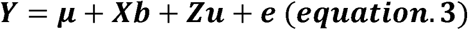

Where, ***Xb*** represents iteratively fitting each SNP in the model. The multivariate equation is as,

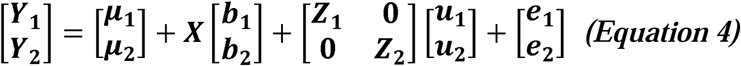

Where μ is the mean, x is a vector of genotypes, and other letters and distribution are as described in previous equations.

### Variance Components and Genomic predictions with Gibbs sampling

Due to the binary nature of Heifer Pregnancy, the ideal way of estimating variance and heritability would be to consider the liability scale (35). The THRGIBBS1F90 (36,37) is one of the BLUPF90 programs (38) that can handle both continuous and binary variables; thus, it has been used to generate Gibbs samples, and in turn, those samples were used by the POSTGIBBS1F90 program to estimate the posterior variances and breeding values. The threshold model (THRGIBBS1F90) was run for 1,000,000 MCMC samples, and samples were saved at every 200 iterations for Heifer Pregnancy and 50 iterations for Days Open and Days to Conception. The initial burn-in was 100,000 samples. Because the BLUPF90 programs accept both genotyped and non-genotyped individuals, all heifers with phenotype information were used for variance component estimation and genomic predictions. For every analysis, the sample and pedigree sizes (3 generations) changed as the individuals with missing phenotypes were not included in the model. The Heifer Pregnancy univariate and multivariate models had the same sample size of 18,039 heifers, and the pedigree contained 47,050 individuals. The univariate Days Open model had 17,938 heifers and 46,919 individuals within the pedigree. On the other hand, the Days to Conception model, among others, had the smallest sample and pedigree size of 14,231 and 40,473 individuals, respectively.

The number of individuals within the contemporary groups increased due to the expanded sample size. Hence, the contemporary group was fit as a fixed effect (rather than random as in the GCTA models). Quality control and relationship matrices were performed using the PREGSF90 program (39). Analyses used the inverse of the H matrix (H^-1^), which was built as a blended matrix of genomic (**G**) and pedigree relationship matrices as described in Aguilar et al. (40–42). In addition, the genomic relationship matrix was produced following the method described by VanRaden (43).

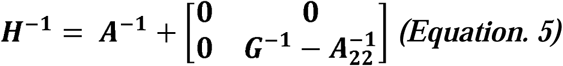

A^-1^ is the inverse of the numerator relationship matrix, and A^-1^_22_ is the inverse numerator relationship matrix for genotyped animals.

The equations described in the GCTA analysis were used to estimate the variance component and breeding values, except that in the models solved using THRGIBBS1F90, the contemporary group had a fixed effect. Consequently, there was no distribution of contemporary group random effect.

The model accuracy and dispersion were calculated using Linear Regression methods (44,45). Selection decisions are typically made regarding the youngest generation, and to avoid data leakage problems, individuals within a contemporary group were kept together when forming validation subsets. As a result, the youngest 15% of individuals were grouped into three validation sets. The first 5% youngest had a missing phenotype for the first validation. The second youngest 5% group had a missing record for the second validation and the same for the third group. The model’s accuracy was calculated by comparing the estimated breeding values of each partial set with the estimated breeding values from the complete set of individuals, as described by Bermann et al.(45). The accuracy formula was modified from Legarra et al. (44).

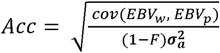

where, *Acc* is the accuracy, cov is the covariance between the estimated whole (EBV_w_) and partial (EBV_p_) model breeding values, F is the mean inbreeding value of the individuals in the validation set, and σ^2^_a_ is the additive genetic variance from the full model.

### De-regressed breeding values for Genome-Wide Association (GWAS)

SNP1101 program suite (46) has been used to perform de-regressed genome-wide association studies (GWASs).

The estimated breeding values divided by their reliabilities from the Gibbs sampling models were used as new phenotypes to perform GWAS, weighted by 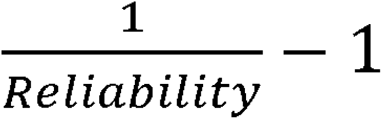 The individual’s reliability was calculated using 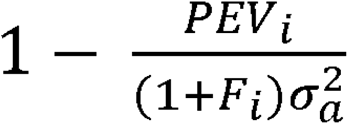 is the individual’s prediction error variance, *F_i_* is the individual’s inbreeding coefficient, and σ^2^_a_ is the additive variance. The genomic relationship matrix was built by VanRaden’s method (43). Animals (heifers and sires) with reliabilities larger than zero were included in the de-regressed EBV GWAS. There were 5,211 animals in the Heifer Pregnancy analysis, 5,237 in the Days Open analysis, and 5,175 in the Days to Conception analysis.

### Nearest Gene within 10Kb

After performing GWAS, the BovineMine v1.6 search tool (47) was used to find genes within 10kb of genome-wide significant SNPs for each trait separately, to ensure strong linkage disequilibrium between the casual gene and associated variant (48).

## Results

### Variance component, heritability, and breeding values estimation Univariate GCTA and GEMMA models

The heifer pregnancy rate among the individuals analyzed only in GCTA and GEMMA was 87.1%, while the overall pregnancy rate among all individuals was 81.3%. GCTA and GEMMA used linear mixed models during variance estimation, but analyses were different in that pre-corrected phenotypes were used in GEMMA throughout this study. Table 2 reports the genetic variance and heritability from univariate GCTA and GEMMA.

**Table 2.** Estimates of genetic variance 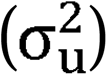, phenotypic variance 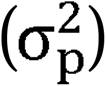, and heritability (h^2^) from univariate models fit in GCTA and GEMMA. Among all three traits, Heifer Pregnancy has a higher heritability than Days Open and Days to Conception.

|  | GCTA |  |  | GEMMA |  |
| Trait | $\sigma_g^2$ | $\sigma_p^2$ | *h*<sup>2</sup> | $\sigma_g^2$ | *h*<sup>2</sup> |
|---|---|---|---|---|---|
| Heifer Pregnancy | 0.0129 ± 0.002 | 0.105 ± 0.005 | 0.123 ± 0.021 | 0.013 | 0.131 ± 0.021 |
| Days to Conception | 100.64 ± 23.14 | 937.44 ± 22.95 | 0.107 ± 0.024 | 105.21 | 0.112 ± 0.025 |
| Days Open | 135.59 ± 29.61 | 1353.04 ± 31.35 | 0.100 ± 0.021 | 134.60 | 0.102 ± 0.021 |

As expected, the reported heritability from GEMMA is higher than that of GCTA; however, the difference is not meaningful. The increase in heritability might be associated with less noise in GEMMA than GCTA due to pre-correcting phenotypes.

### Bivariate GCTA and GEMMA

Bivariate Heifer Pregnancy and Days Open models resulted in genetic correlations of -0.61 ± 0.095 and -0.63 ± 0.020 for GCTA and GEMMA, respectively. The variance estimates and heritabilities were not different from the univariate model. Not only was there a convergence problem for a bivariate model of Days to Conception and Heifer Pregnancy, but interpretation of results from such a bivariate model that includes Days to Conception would not be easy due to the missing records on non-pregnant heifers.

### Gibbs Sampling Models variance components and genomic predictions Univariate and bivariate outcomes

The fixed effects from Gibbs sampling models are compared to the effects from linear models (GCTA) in Table 3. For Heifer Pregnancy, the sign of the effects switched between the linear and liability scales. Older heifers and longer season lengths increased the proportion of heifers that were pregnant. For Days to Conception and Days Open, the Gibbs models with larger contemporary groups estimated smaller effects of age on fertility. Also due to the increased sample size and larger contemporary groups, there were some differences in the estimated breeding values from the GCTA versus BLUPF90 analyses (Supplementary Figure 3). However, there was still a strong linear relationship between the EBVs from GCTA and the EBVs from BLUPF90. Further, this relationship was stronger for Days Open compared to Days to Conception.

**Table 3.** Heifer’s age and season length estimated effect from linear and Gibbs sampling models on Heifer Pregnancy, Days to Conception, and Days Open.

| **Traits** | **Heifer Pregnancy** |  | **Days to Conception** |  | **Days Open** |  |
|  | **Linear** | **Gibbs** | **Linear** | **Gibbs** | **Linear** | **Gibbs** |
|---|---|---|---|---|---|---|
| Heifer’s Age | 0.0003 ± 0.0002 | - 0.0004 ± 0.00024 | -0.178 ± 0.0189 | - 0.0164 ± 0.005 | - 0.176 ± 0.0217 | - 0.0204 ± 0.00438 |
| Season Length | 0.0076 ± 0.0018 | - 0.00166 ± 0.000565 | 0.0643 ± 0.0168 | - 0.0798 ± 0.0120 | 0.110 ± 0.0195 | 0.141 ± 0.0136 |

There was not much difference between heritability estimates from previous linear models (GCTA & GEMMA) and the estimates from the Gibbs models. Only Days to Conception showed a small change (0.107 to 0.075, Tables 2 and 4). Table 4 shows the univariate outcomes from posterior distributions, with posterior means reported. Supplementary Figures 4 to 6 show the trace and histogram plots for Gibbs samples from univariate models and the corresponding genetic variance and heritability. In general, there were no convergence issues with Gibbs sampling models.

**Table 4.** The number of samples, mean, standard deviation, high posterior density (HPD), autocorrelation, and heritability (h^2^) estimates from the posterior distribution of the univariate threshold model.

| **Trait** | **MCMC samples** | **Posterior Mean** |  | **HPD** |  | **Autocorrelation** |  | **h<sup>2</sup>** |
|  |  | **Genetic** | **Residual** | **Genetic** | **Residual** | **Genetic** | **Residual** |  |
|---|---|---|---|---|---|---|---|---|
| Heifer Pregnancy | 4500 | 0.117 ± 0.048 | 0.861 ± 0.0160 | 0.032; 0.21 | 0.833; 0.893 | 0.232 | 0.013 | 0.119 |
| Days to Conception | 18000 | 76.7 ± 18.84 | 947.0 ± 22.46 | 41.7; 113.8 | 903.6; 991.6 | 0.258 | 0.125 | 0.0749 |
| Days Open | 18000 | 170.61 ± 31.57 | 1495.0 ± 33.83 | 112.40; 233.6 | 1432; 1563.0 | 0.129 | 0.07 | 0.102 |

The Heifer Pregnancy and Days Open bivariate model yielded a correlation of 0.86, considering that the Heifer Pregnancy solutions were on the liability scale. Furthermore, the heritability estimates from the bivariate model were the same as univariate models thus, they were not reported here. Even though a genetic correlation between Heifer Pregnancy and Days to Conception was not estimated, Supplementary Figure 7A shows nearly no relationship between Heifer Pregnancy and Days to Conception. Supplementary Figure 7B shows a stronger trend between Days Open and Heifer Pregnancy, however, many heifers with poor Heifer Pregnancy EBVs had near average Days Open EBVs. There was general agreement between Days Open and Days to Conception EBVs (Figure 2), with more spread in Days Open EBVs.

**Figure 2.**
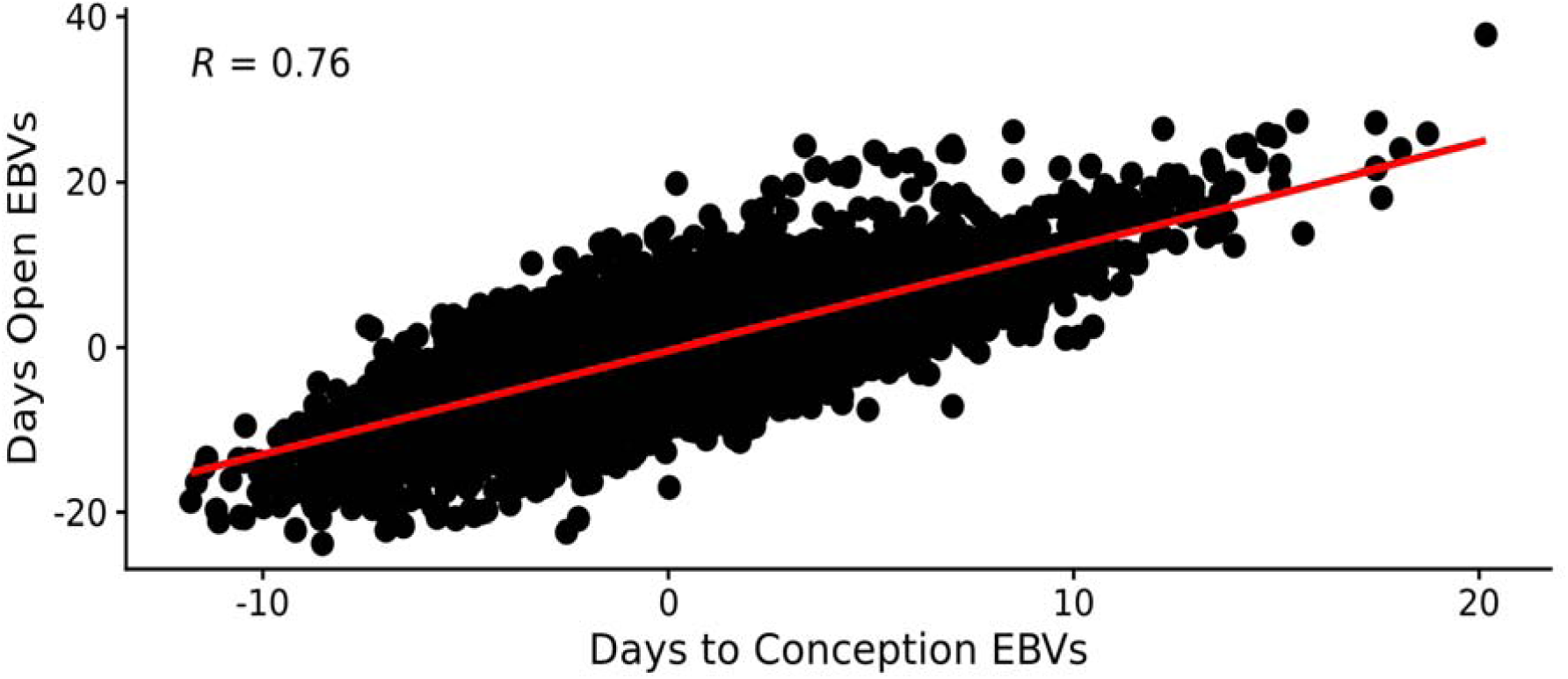
Scatterplot of Days Open (DO) and Days to Conception (DC) estimated breeding values (EBVs). The estimated breeding values (EBVs) correlation between the two traits was 0.76

### Accuracy of the model

Three sets of contemporary groups containing the youngest heifers were selected as the validation sets to calculate the model accuracy. Among the three traits, the model that fit Days to Conception resulted in higher accuracy of 0.38 ± 0.02, while Days Open and Heifer Pregnancy accuracies were 0.33 ± 0.03 and 0.25 ± 0.05, respectively. Figure 3 shows the correlation among EBVs in full and partial models for Heifer Pregnancy, Days to Conception, and Days Open in all three validation sets used to calculate the accuracy. The Pearson correlation coefficient and slope between full and partial EBVs from every validation set are in Supplementary Table 1. The average slope was 0.655, 0.836, and 0.850 for Heifer Pregnancy, Days to Conception, and Days Open, respectively. Overall, there was an underdispersion of the estimated breeding values for the partial sets given that the slopes are less than 1.

**Figure 3.**
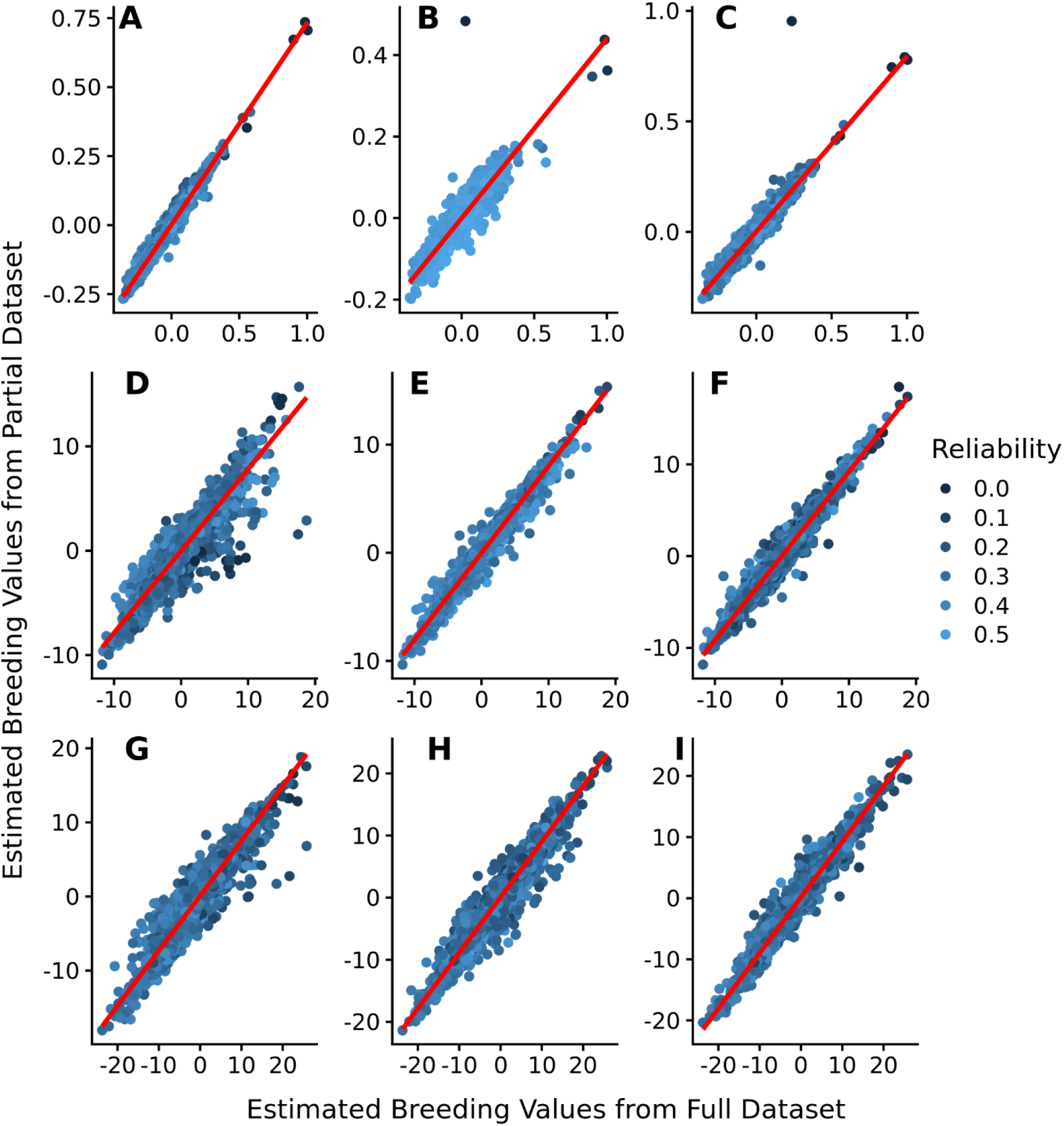
The relationship between full and partial breeding values in the validation set of which the first row from A to C, are for Heifer Pregnancy, D to F for Days to Conception, and G to I for Days Open. The columns represent the validation set (In which A, D, G are for the first validation set, B, E, H, are for the second, lastly, C, F, I, are for the third validation set).

To further assess the predictive performance, we assessed the reliabilities for each trait (Table 5). Although the model accuracy was higher for Days to Conception, the reliabilities were higher for Days Open.

**Table 5.** Reliabilities for Heifer Pregnancy, Days to Conception, and Days Open for individuals with genotypic information.

| **Trait** | M**inimum** | M**ean** | M**aximum** | **Standard Deviation** |
|---|---|---|---|---|
| Heifer Pregnancy | 0 | 0.1931 | 0.422 | 0.072 |
| Days to Conception | 0 | 0.223 | 0.493 | 0.072 |
| Days Open | 0.0792 | 0.419 | 0.667 | 0.075 |

### Genome-wide association (GWAS) for SNP effect Univariate GCTA and GEMMA

There was a lack of power in the GCTA univariate GWAS for all three traits as none of the SNPs reached the standard genome-wide significance level (p-value = 5.0e-08) for common variants. However, for associations with Heifer Pregnancy, 62 SNPs found on chromosomes 2, 3, 4, 17, 18, 23, 25, and 26 reached the suggestive genome significance threshold level (p-value = 1.0e-05) in both GCTA and GEMMA univariate models (Figure 4). Among those, 47 SNPs were significantly associated with Heifer Pregnancy at the False Discovery Rate (FDR) less than 0.05, distributed on chromosomes 2, 3, and 23. Also, 12 SNPs on chromosomes 1, 2, 6, 13, and 24 for Days to Conception and 10 SNPs on chromosomes 8, 10, 12, and 22 for Days Open, reached suggestive significance levels (Manhattan and QQ plots in Supplementary Figure 8). The SNP associations were weaker with Days to Conception and Days Open than Heifer Pregnancy. Neither Days to Conception nor Days Open have a significant SNP at the FDR < 0.05. Overall, there was an increase in statistical significance from GCTA to GEMMA (Figure 4). Apart from the SNPs that reached the suggestive significance level in GCTA, GEMMA showed additional 5 SNPs to reach the suggestive level, and 2 SNPs on chromosome 23 were significant at the genome-wide cutoff level (p-value < 5e-08), and 60 SNPs were significant at the 0.05 FDR.

**Figure 4.**
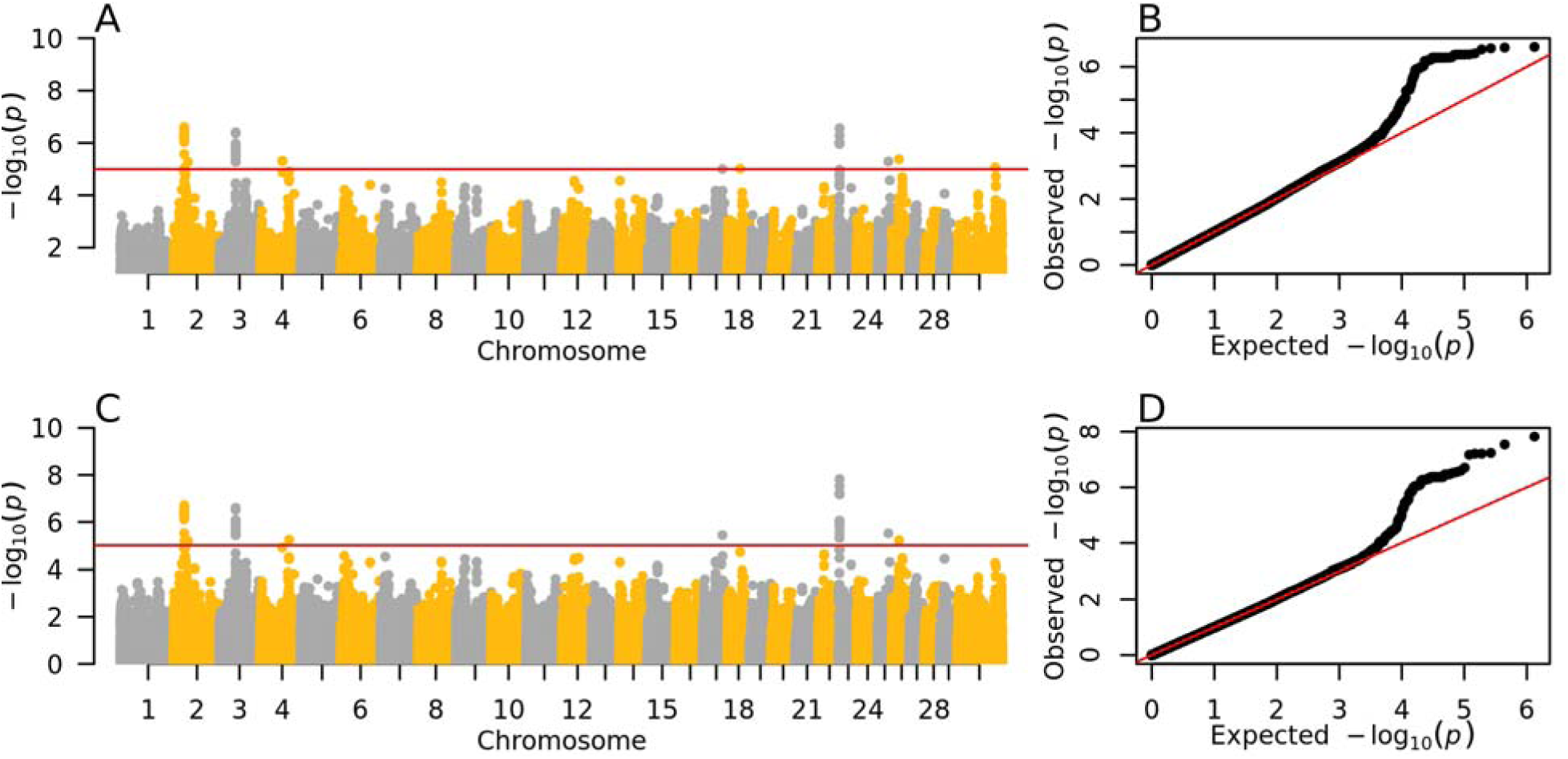
Manhattan plot and QQ plot for (A and B, respectively) GCTA and (C and D, respectively) GEMMA univariate GWAS in Heifer Pregnancy. The red line in the Manhattan plot shows a cutoff level at the p-value of 1e-05. There was an increase in power from GCTA to GEMMA, and the deviation from the red line in QQ plot shows an association between SNPs and the traits of interest (Heifer Pregnancy).

### Bivariate GEMMA

As described by Stephens 2013, assessing the SNP association using a bivariate model is advantageous when two or more traits are believed to be correlated or affected by the same genes (49). During the bivariate GWAS analysis in GEMMA, both Heifer Pregnancy and Days Open were analyzed, given that those traits are genetically correlated. Among 662,044 SNPs, 59 reached the significance level (p-value = 1.0e-05) and 38 SNPs were significant at the FDR less than 0.05. In addition to the chromosomes from the univariate models, there was a significant SNP on one more chromosome (BTA1) from the bivariate (Figure 5).

**Figure 5.**
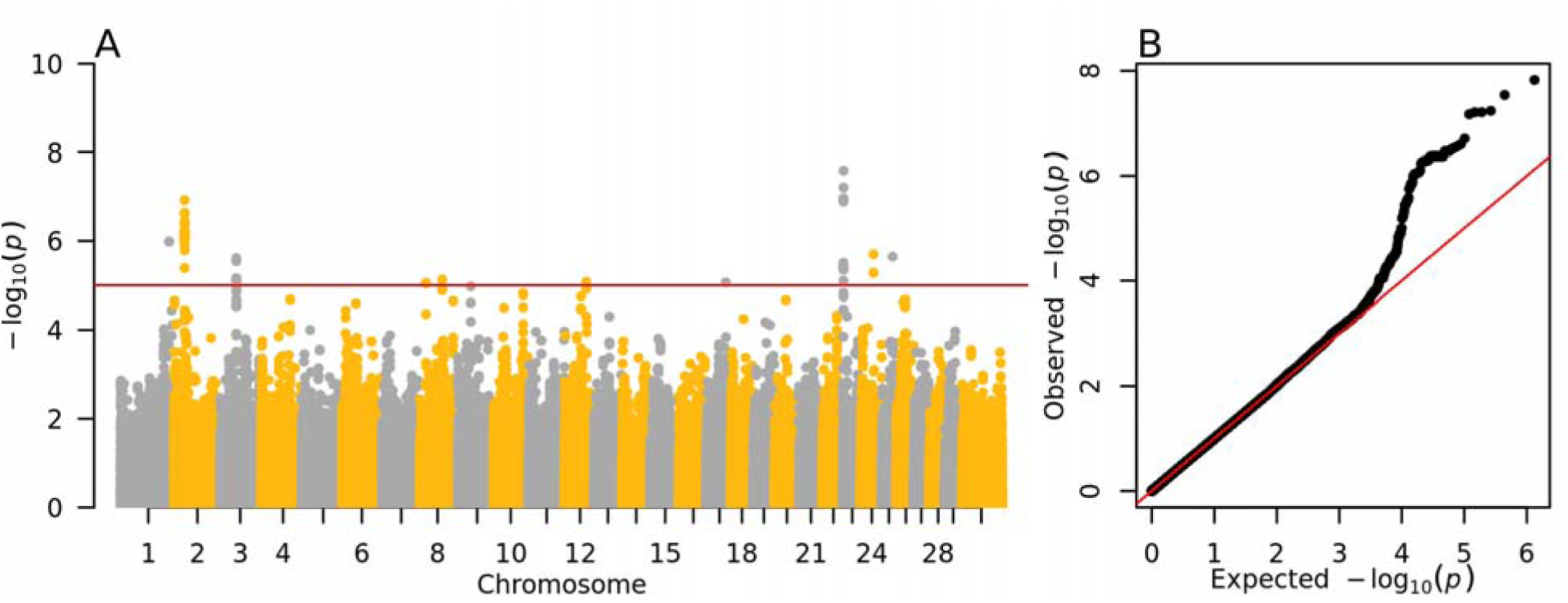
Manhattan plot (A) and QQ plot (B) for GEMMA bivariate GWAS in Heifer Pregnancy and Days Open. The red line shows the suggestive significant level (p-value = 1e-05).

### De-regressed Estimated Breeding Value (EBV) GWAS

Before performing the de-regressed EBV GWAS, the reliability was calculated from the Gibbs sampling models (Table 5). With de-regressed EBVs, all the variation in the formed pseudo-phenotypes is due to additive genetics; therefore, more power was expected than using the actual phenotypes. On the contrary, the lack of statistical significance was observed, especially for Days Open and Days to Conception. There were 185 significant SNPs at the cutoff of 5% FDR (q-value = 0.05) for Heifer Pregnancy, and there were no significant SNPs in association with Days to Conception or Days Open (Supplementary Figure 9).

### Nearest genes within 10kb and Gene set enrichment analysis

There were six unique genes (in addition to those listed in Table 6 there are LOC112445875 and *SLC38A11*) for Heifer Pregnancy and Days Open linear bivariate analysis. At the Benjamin-Hochberg cutoff level of 0.05, the genes tagged in bivariate GWAS resulted in 8 enriched gene set terms (Table 6). From de-regressed EBV GWAS, there were 86 unique genes for Heifer Pregnancy at a q-value of 0.05. There were no genes for Days Open as none of the SNPs reached at least the suggestive genome-wide significant level. On the other hand, there were no enriched gene terms from de-regressed GWAS for Heifer Pregnancy, Days to Conception, and Days Open. A couple of genes (*ARL2*, *MYO3B*, *CADM2*, *WWOX*, and *ENOX1*) found from de-regressed GWAS were identified by the human GWAS catalog to influence body mass index, hip index, shape, and circumference, waist-hip ratio, and age at first intercourse. *BSCL2*, *ABCG2*, and *GRID2* were identified from other studies to have an impact on fertility in different species like humans and rats (discussed later). The genes and gene set enrichment terms observed from other analyses are listed in Additional File 1 (Supplementary Tables 1 through 5).

**Table 6.** Gene terms at Benjamin-Hochberg correction p-value < 0.05 in association with Heifer Pregnancy and Days Open.

| **Source** | **Term name** | **Intersections** | **P-value** |
|---|---|---|---|
| GO:BP | Hexose phosphate transport | *SLC37A1* | 0.0224 |
| GO:BP | Glucose-6-phosphate transport | *SLC37A1* | 0.0224 |
| GO:BP | Phosphate ion transmembrane transport | *SLC37A1* | 0.0358 |
| GO:BP | Phosphate ion transport | *SLC37A1* | 0.0391 |
| GO:BP | Inorganic ion transmembrane transport | *SCN3A*, SLC37A1 | 0.0391 |
| GO:BP | Regulation of postsynaptic neurotransmitter receptor activity | *DLGAP1* | 0.0391 |
| KEGG | Glutamatergic synapse | *DLGAP1* | 0.0394 |
| KEGG | Taste transduction | *SCN3A* | 0.0394 |

## Discussion

In this study, the heifer pregnancy rate was 87.1%, which falls in the range of 75-95%, as reported in previous studies (15,50). Maintaining a high pregnancy rate is critical because problems associated with this trait are the leading cause of culling in the beef industry (51). Although fertility traits are pivotal in the beef and dairy industry (9,52–54), they are notorious for their low heritability, making it hard to make genetic progress (51,55).

The fixed effects were small, and the negative sign shows that the increase in the heifer’s age will result in reduced Days Open and Days to Conception; however, the increase in season length will increase both Days Open and Days to Conception. The effect of both heifer’s age and season length from Gibbs sampling models was relatively smaller than for linear models (for Days Open and Days to Conception). The reduced effect from the linear model to Gibbs sampling suggests that the effect of both heifer’s age and season length on the analyzed traits might be negligible when considering large contemporary groups.

The current study confirms the low heritability of fertility traits. Even though the scaled heritability from the linear model was high (0.33), the threshold model (designed to handle binary data) gave estimates similar to that of non-scaled linear models. The linear and threshold models resulted in Heifer Pregnancy heritability between 0.119 to 0.131 (Tables 2 and 4). This heritability is comparable to the 0.12 ± 0.01 Heifer Pregnancy heritability reported by Boldt et .al (15) in Red Angus. Various Heifer Pregnancy heritability estimates have been obtained across the breeds for the past years. For instance, Toelle and Robison reported the heifer pregnancy rate heritability of 0.06 among the Hereford breed (56). Within the same breed, Evans et al. found the heritability of 0.138 ± 0.08 (12). Also, in Angus heifers, the pregnancy heritability was estimated to be between 0.13 and 0.27 (50,57), and in Brangus, 0.07 (17). Overall, many breeds show a low estimate of Heifer Pregnancy heritability. In their study, Martínez-Velázquez et al. combined nine breeds in one analysis, resulting in the heritability of 0.14 ± 0.03 (58). Although the *Bos taurus* breeds show a low heifer pregnancy heritability, the inverse seems true for *Bos indicus* breeds. For example, the Nellore breeds showed a high Heifer Pregnancy heritability estimated to be between 0.37 to 0.57 (59–61). It is not surprising that the heritability among *Bos taurus* and *Bos indicus* is different because these subspecies have distinct physiological differences that might explain such disparity.

Apart from Heifer Pregnancy, this study also considered two more fertility traits, Days to Conception and Days Open, which are novel in the U.S. beef industry. Reports regarding Days Open and Days to Conception in the beef industry are sparse. In a study from Spain, the reported heritability of Days Open in beef cattle ranged from 0.09 to 0.197 (62). That range matches the obtained one in the current study, though the definition of days open (days from one calving to the next conception) does not quite match the present study’s definition. In the dairy industry, the exact definition of Days Open - days from calving to next conception - has been used, and several studies reported the heritability between 0.02 to 0.06 (1,63–68). The interval from first to successful AI in the study of black Japanese cows by Setiaji and Oikawa is close to Days to Conception in this study, and the obtained heritability was 0.028 (65). The reported heritabilities in the current study seem to be higher than those reported from the dairy industry. That might be predicated on the decline of reproductive genetic merit of dairy cows while breeders focused on improving production traits (*i.e.*, milk yield) (69). The fact that the estimated heritabilities are not zero, though small, shows that there is opportunity for improving the genetics of fertility traits considering the advancement of methods for accurately collecting, generating, and analyzing data.

The genetic correlation between Days Open and Heifer Pregnancy from the linear model was -0.61. The threshold model resulted in a 0.85 correlation, and the positive direction was because the solutions for Heifer Pregnancy were on the liability scale. To the authors’ knowledge, there has not been any known study that evaluated the genetic correlation between Days Open and Heifer Pregnancy among beef cattle. However, some studies assessed the correlation with other fertility traits. The correlation between pregnancy rate and days open in Japanese black cows was -0.92 (65). The difference in correlation with the current study may be caused by how traits are defined and breed differences. The significant correlation between Days Open and Heifer Pregnancy suggests that some common genes affect both traits. Selection for lower Days Open, would result in a correlated response of improving Heifer Pregnancy.

The Heifer Pregnancy model resulted in lower accuracy than Days to Conception and Days Open models. That is expected as the quantitative variables contain more information than binary variables (70). Therefore, selecting Days to Conception or Days Open might lead to more rapid genetic improvement than selection on Heifer Pregnancy. The mean slope that resulted from the validation sets was less than 1 for all traits which shows an under-dispersion, and that might be because of the nature of the fertility traits (low heritability), and the need for thousands of samples that are required for accurate predictions in lowly heritable traits.

Most of the previous studies on beef fertility used traditional genetic approaches (prediction based on pedigrees) for variance and heritability estimation, and almost none considered the model validation. Historically, fertility traits were overlooked during selection decisions based on low heritability estimates. The current study agrees with the low heritability status of Heifer Pregnancy, Days Open, and Days to Conception, but the model accuracies indicate that genomic selection can successfully improve these traits. If national beef cattle evaluations utilize quantitative measure of fertility, beef producers should start to observe improving fertility traits.

The bivariate linear mixed model of Heifer Pregnancy and Days Open gave 6 unique genes classified into 8 gene ontology terms (Table 6). Those genes are *DLGAP1*, *FBXO21*, *LOC112445875*, *SCN3A*, *SLC37A1*, and *SLC38A1*. According to the GWAS catalog (71), most of those genes (*DLGAP1*, *FBXO21*, *SCN3A*, and *SLC38A11*) are related to body mass index traits in humans; suggesting these genes modulate Heifer Pregnancy, Days Open or other fertility traits via metabolism’s influence on fertility.

From de-regressed breeding values GWAS, there were 185 SNPs that reached the significance level resulting in 86 genes (Supplementary Table 5). Genes *ARL2*, *MYO3B*, *CADM2*, *WWOX*, and *ENOX1* are indicated in the human GWAS catalog to be associated with body mass index (71). In mice, Yan et al. 2018 found that an increase in *CADM2* expression levels was associated with an upsurge in body weight, therefore, they concluded that the gene has an important role in maintaining energy balance (72). Researchers found *GRID2* among genes associated with the postpartum interval in Indian buffalo (73). In addition, in human GWAS studies, *GRID2* is associated with hematopoietic prostaglandin D synthase levels (74), as well as body mass index and weight traits (75). It has been well documented in human studies that the discrepancies in body weight and obesity are associated with infertility risks as they disrupt hormonal functions and lead to ovulatory disorders (76,77). The same concept is true for beef heifers and cows, however, in beef cattle it is more frequently seen that thin heifers (poor body condition scores) have decrease fertility (78). In addition to the genes that influence body weight and obesity, the current study located genes *BSCL2*, *ABCG2*, and *GRID2* that have been acknowledged in previous studies to have an influence on reproductive traits among different species. *BSCL2* which encodes for seipin protein is highly expressed in the human and rat brain and testis, and mutations in that gene have been associated with male infertility and congenital lipodystrophy, which is the lack of adipose tissue from birth (79,80). In their knockout study, Ebihara at al. 2015 did not find any association of *BSCL2* with female rat infertility (79) probably because their focus was on males, but there is evidence that the presence of lipodystrophy in females among humans disrupts hormonal activities hence, infertility (81,82). Given the results from the aforementioned studies, there is a possibility that a variant affecting *BSCL2* might influence heifer pregnancy.

In the dairy industry, a mutation in *ABCG2* has been associated with milk composition and production (83,84) while the current study proposes that there might be an association between this gene and pregnancy. Not only does the current study define heifer pregnancy as the ability of a heifer to conceive, but she also must produce a live calf at the end of pregnancy. The *ABCG2* gene encodes a breast cancer resistance protein (BCRP) in humans with the function of protecting the fetus from foreign toxic substances that may cross the placenta (85). In their study, Wang et al. 2006 found that progesterone that maintains the pregnancy also induces the expression of BCRP in BeWo human placental cells (86); therefore, that might be another indication of the function that the *ABCG2* gene might be playing in maintaining pregnancy in beef cattle, but additional studies are needed to confirm this.

Contrary to the expectation, a drastic reduction in power for the SNP effect was observed; thus, very few genes were associated with the analyzed traits while using de-regressed EBV for GWAS. One possible reason for that might be the small reliability of the estimated EBVs, and it implies that an enormous sample size with phenotypic and genotypic information is needed to conduct analyses on fertility that will result in high reliability, hence, the gain of power.

## Conclusion

The increased recording of phenotypes and broader genotyping are promising to increase the prediction accuracy in hard-to-predict reproductive traits. The current study estimated the genetic parameters for Heifer Pregnancy, Days to Conception, and Days Open, which are easy to measure fertility traits with ample information for genomic studies. Both linear and threshold models result in almost the same heritability for binary traits, indicating the robustness of the developed linear model tools that successfully handle binary data. Like the previous studies, the heritability of fertility was relatively low. The strong correlation between Days Open and Heifer Pregnancy shows that indirect selection for one of these traits can be used to improve the overall reproductive performance in Red Angus.

Furthermore, despite the variation in Days to Conception heritability, this trait yielded highest model accuracy of the analyzed traits. However, among the three traits, Days Open had higher reliabilities and relatively similar accuracy; therefore, it should be incorporated in the evaluation and selection of breeding candidates. Some genes were associated with Heifer Pregnancy, Days to Conception, and Days Open, with many genes related to adiposity (body mass index). Further studies are needed to confirm the influence of the obtained genes and their corresponding gene terms on heifer reproductive traits. While the current study considered only one breed, future studies should try multibreed analysis with a large sample size to confirm the effect of associated genes (*BSCL2*, *ABCG2*, and *GRID2*) on beef heifer fertility and the feasibility of Days to Conception and Days Open, which are considered novel traits in the U.S. beef industry.

## Declarations

### Ethics approval and consent to participate

There was no consent needed, as the analysed data was retrieved from an existing database of industry data.

### Consent for publication

Consent for publication was received from the Red Angus Association of America.

### Availability of data and materials

The data that support the findings of this study are available from Red Angus Association of America, but restrictions apply to the availability of these data, which were used under data use agreement for the current study, and so are not publicly available. Data are however available from the authors upon reasonable request and with permission of Red Angus Association of America.

### Authors’ contributions

JED conceived this research. JED and ET designed the analyses. TNR imputed genotypes. ET analysed data. ET and JED interpreted data. ET and JED drafted the manuscript. EK substantively revised the manuscript. All authors read and revised the manuscript.

## Acknowledgments

Thank you for the Red Angus Association of America and their members for providing the dataset that was used for this study.

