## Additional File 1 for "Genomics of heifer pregnancy, days to conception, and days open in Red Angus heifers"

**Additional File 1: Supplementary Figures**

**A**

**B**

**C**

**D**

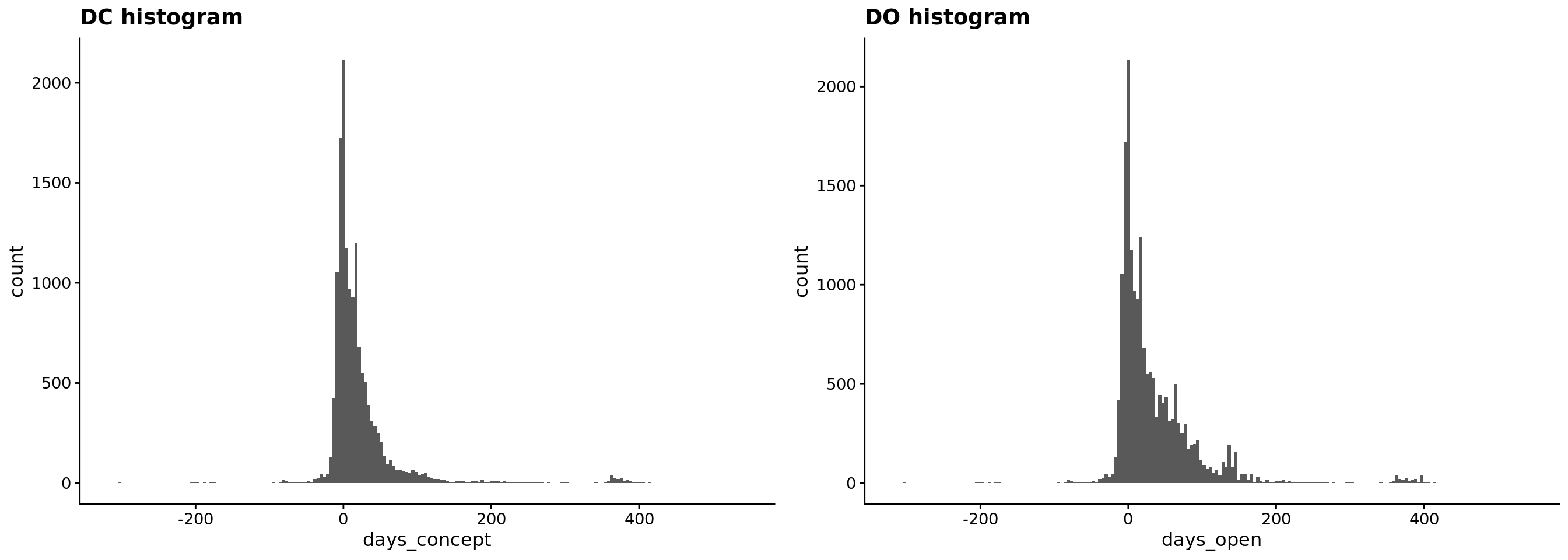

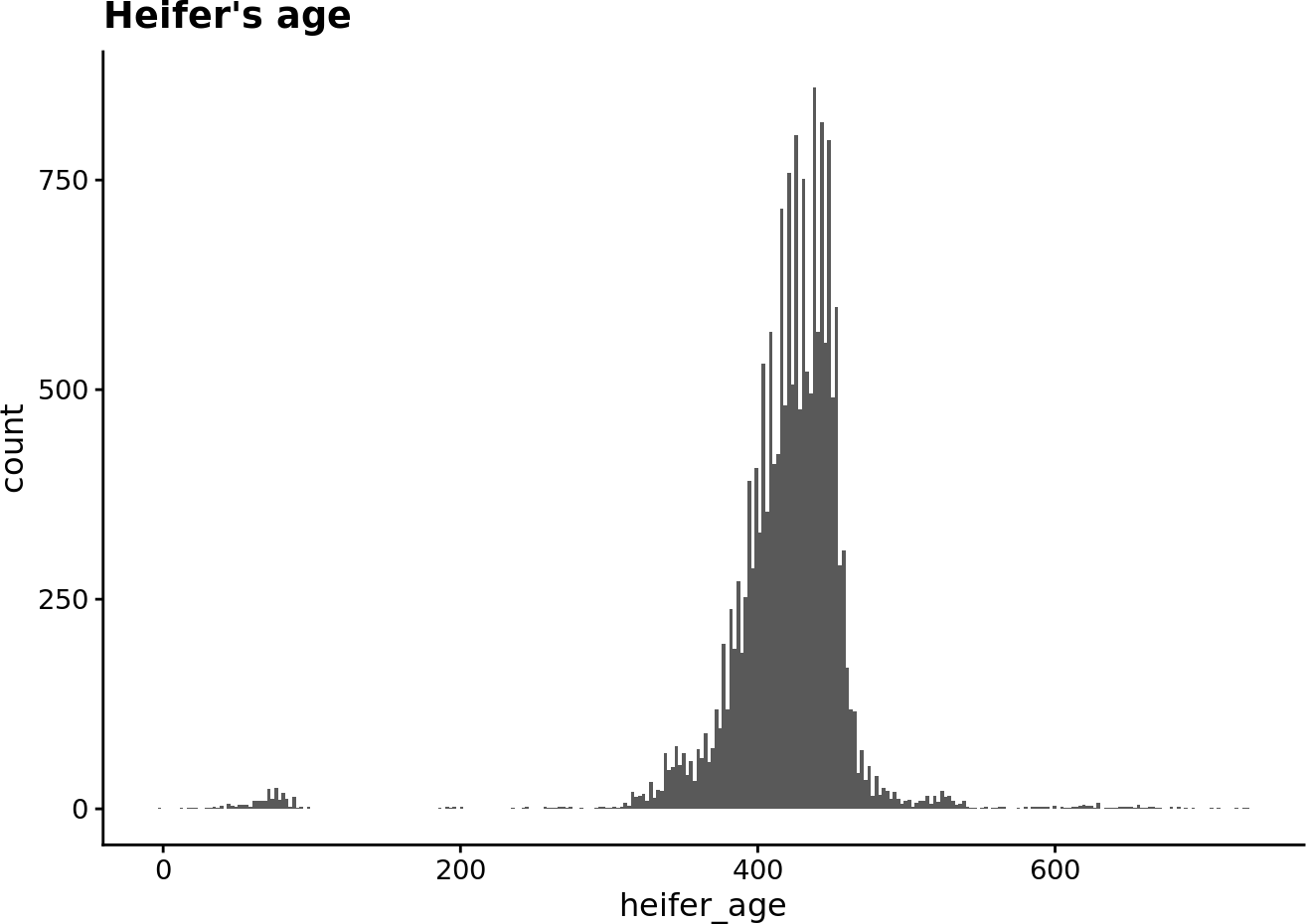

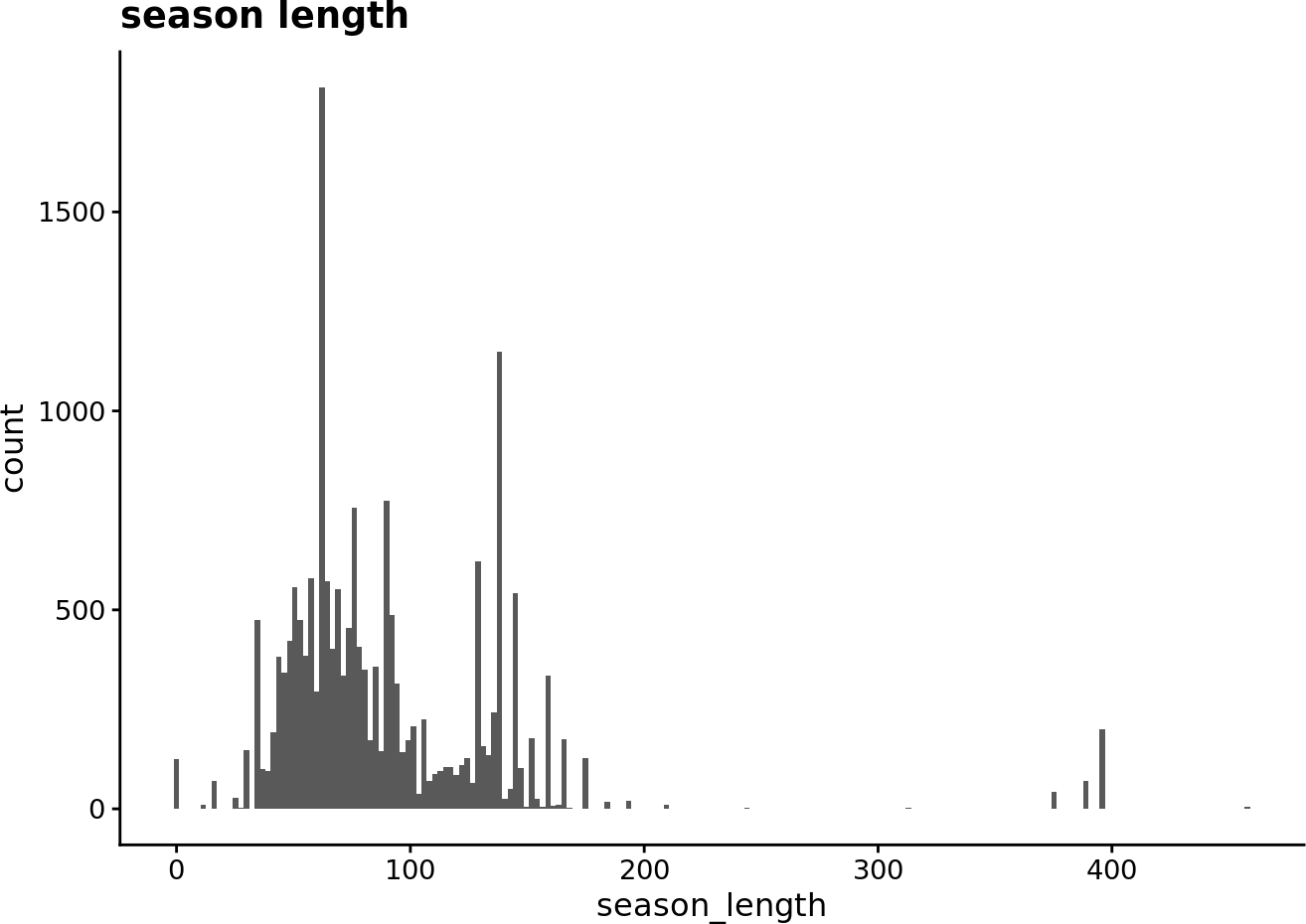

**Supplementary Figure 1.** The histogram of raw data for (A) days to conception, (B) days open, (C) age, and (D) season length before quality control. For days intervals (days to conception and days open), individuals less -50 and above 200 days were identified as outliers. For age, many individuals are within 300 and 500 days old, while season length with many individuals ranges 0 to 200 days.

**Supplementary Figure 2.** Distribution of (A) heifer’s age, and (B) season length after quality control.

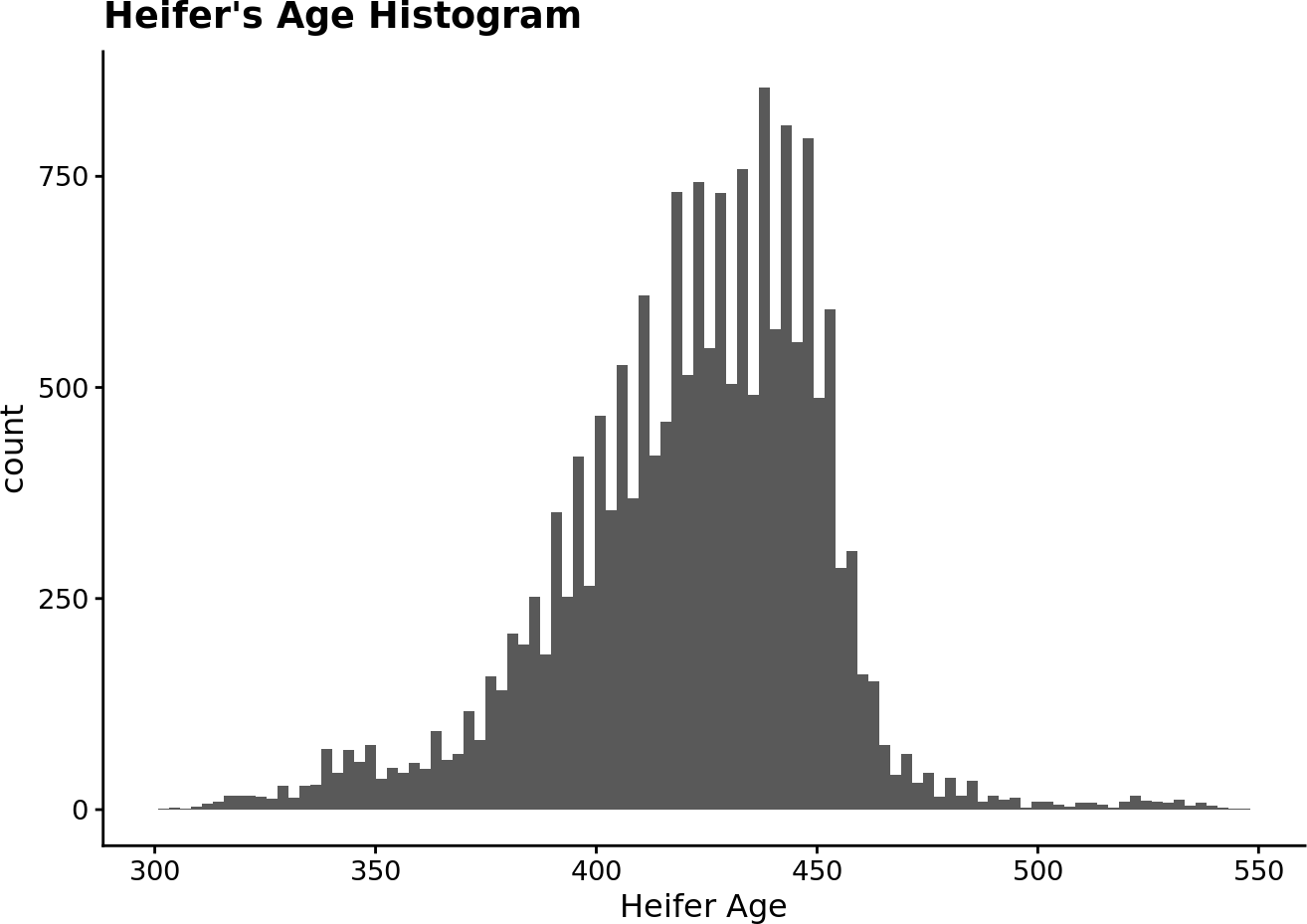

**A**

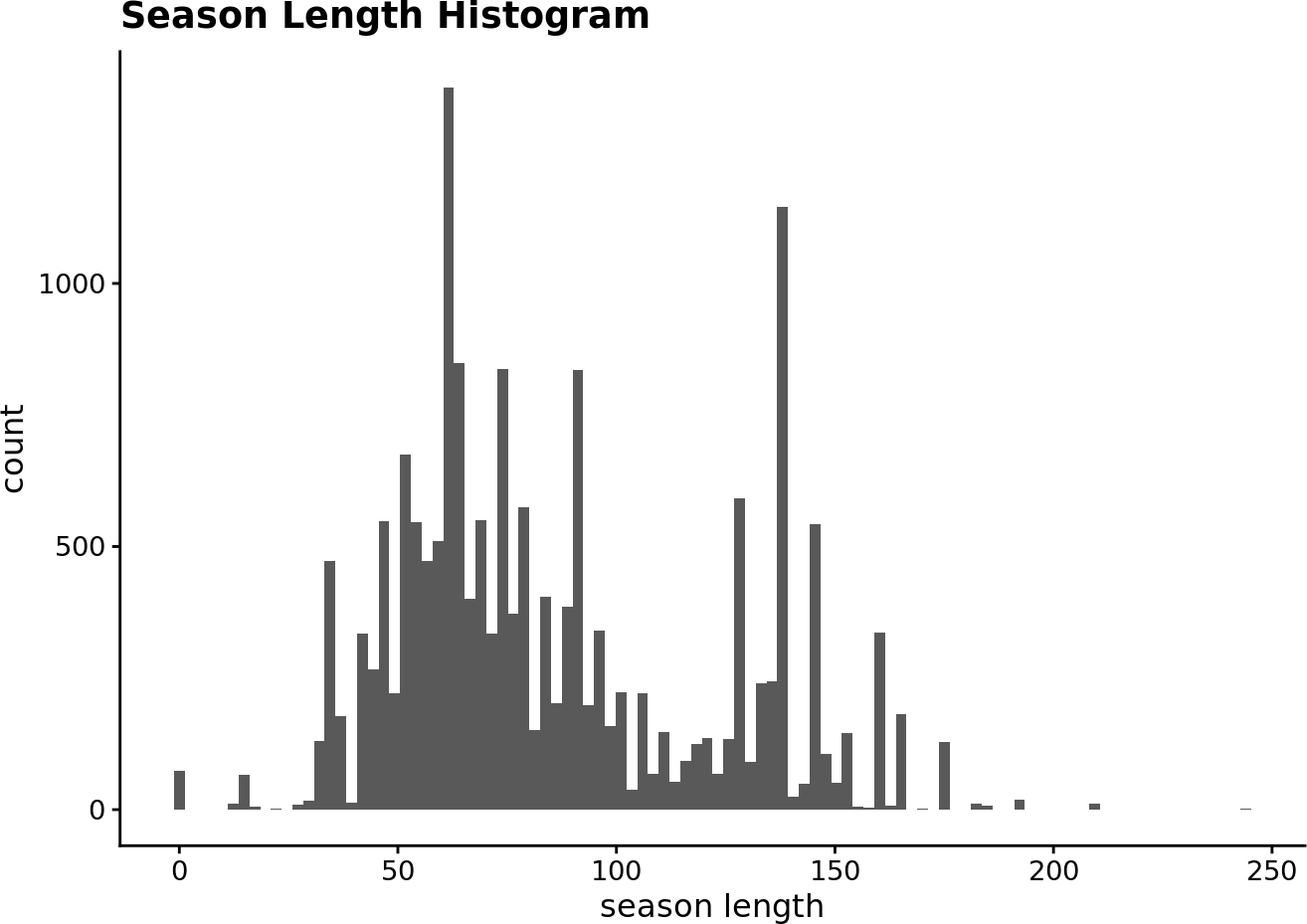

**B**

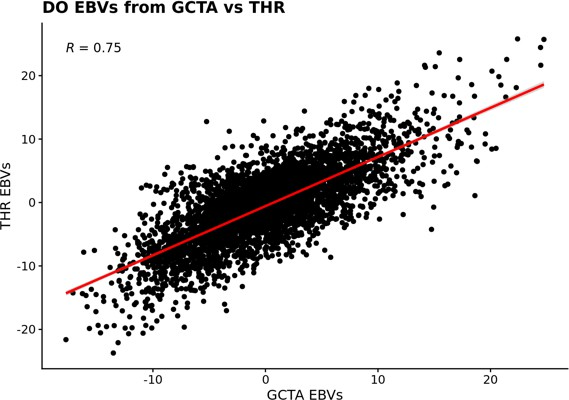

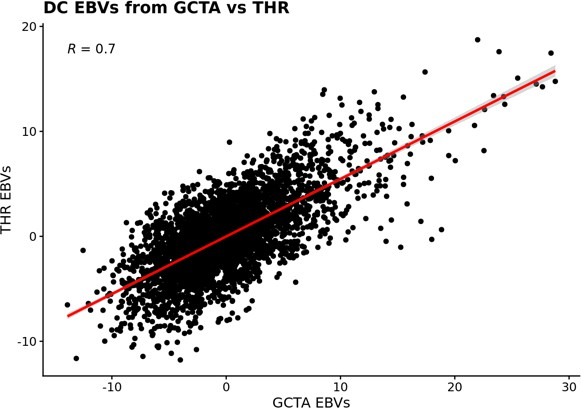

**B**

**A**

**Supplementary Figure 3**. EBVs relationship from Gibbs sampling (THR) and linear model (GCTA) for (A) days open and (B) days to conception. The red lines show the regression line while R is the correlation between breeding values.

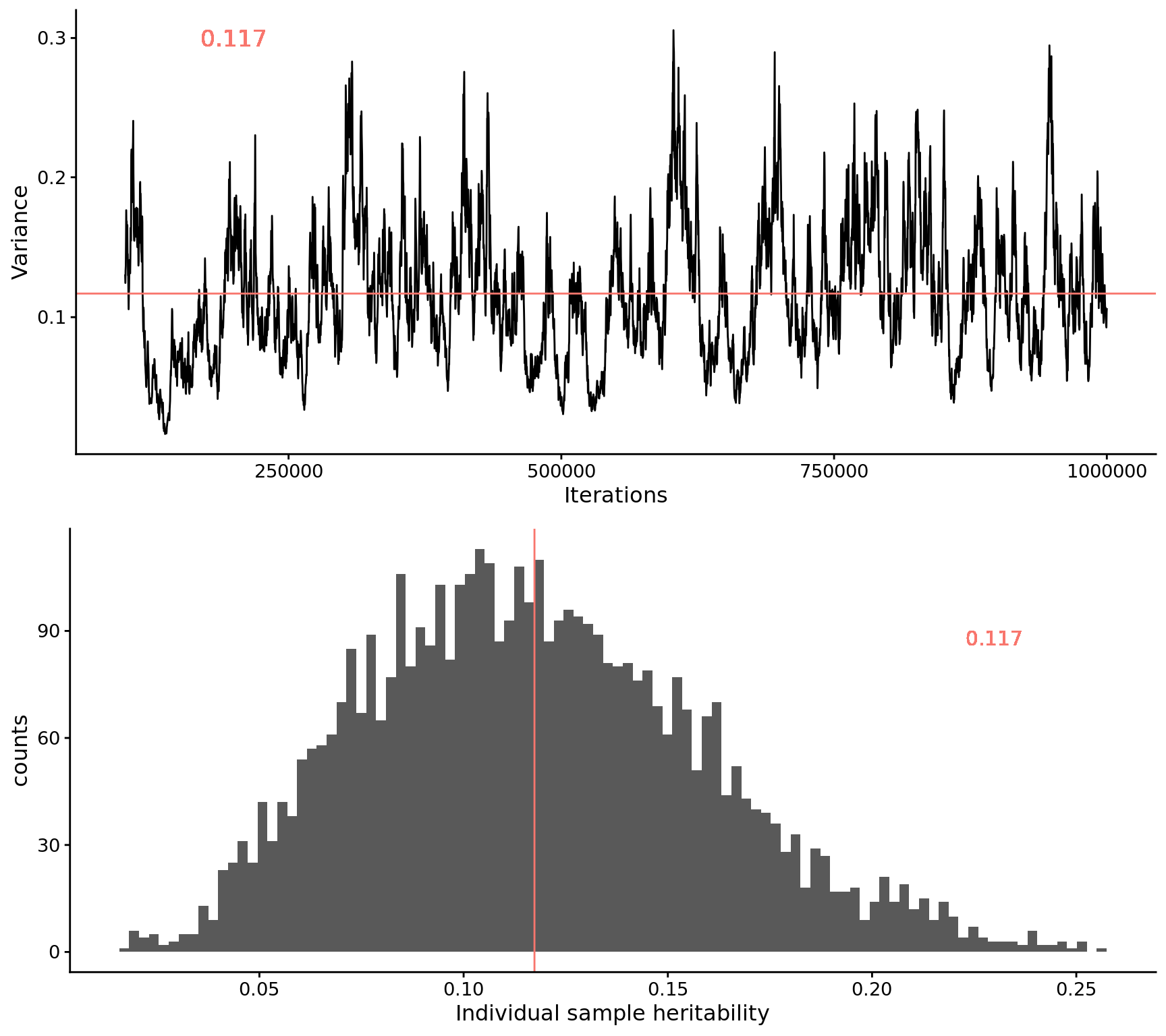

**A**

**B**

**Supplementary Figure 4**. Trace (A) and histogram (B) plots for Heifer pregnancy, that show the convergence in threshold models using Gibb’s sampling. The red line and their corresponding value show the mean posterior variance and heritability for trace plots and histograms, respectively.

**B**

**A**

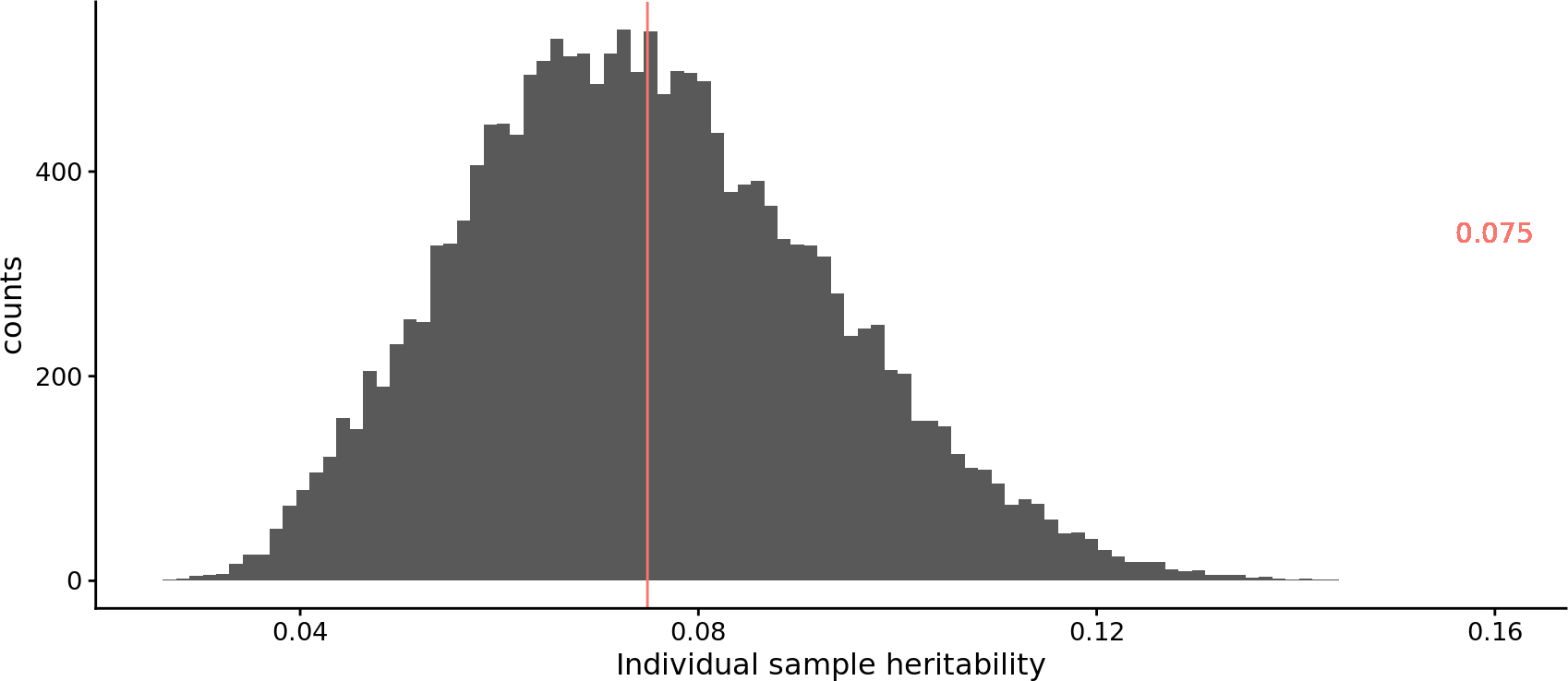

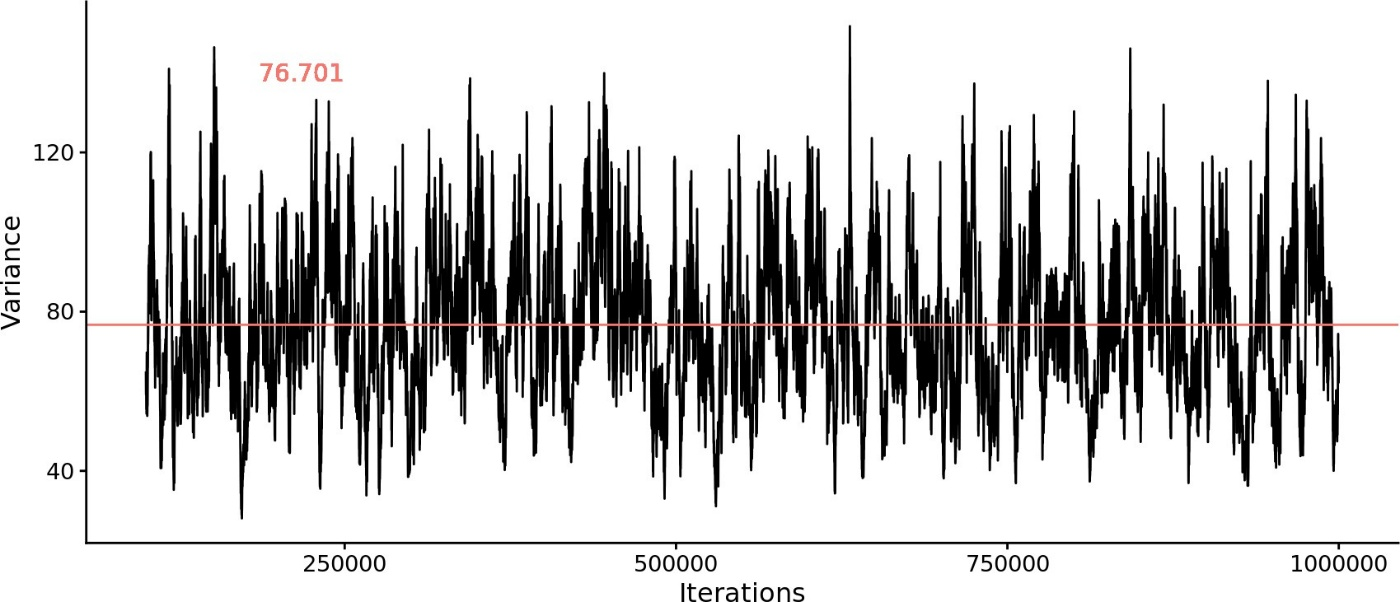

**Supplementary Figure 5.** Trace (A) and histogram (B) plots for Days to Conception that show the convergence in threshold models using Gibb’s sampling. The red line and their corresponding value show the mean posterior variance and heritability for trace plots and histograms, respectively.

**Supplementary Figure 6**. Trace and histogram plots for (a) Heifer pregnancy, (b) days to conception, (c) days open that show the convergence in threshold models using Gibb’s sampling. The red line and their corresponding value show the mean posterior variance and heritability for trace plots and histograms, respectively.

**B**

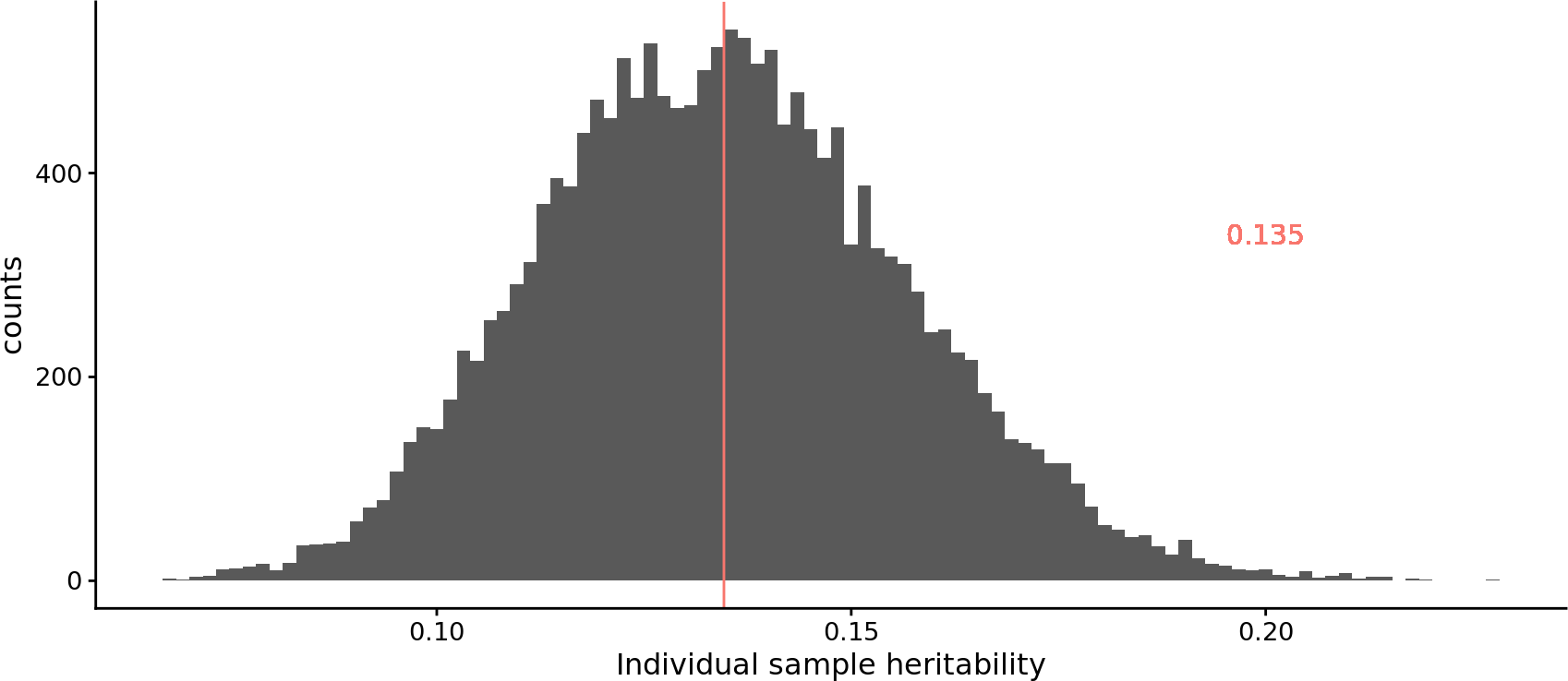

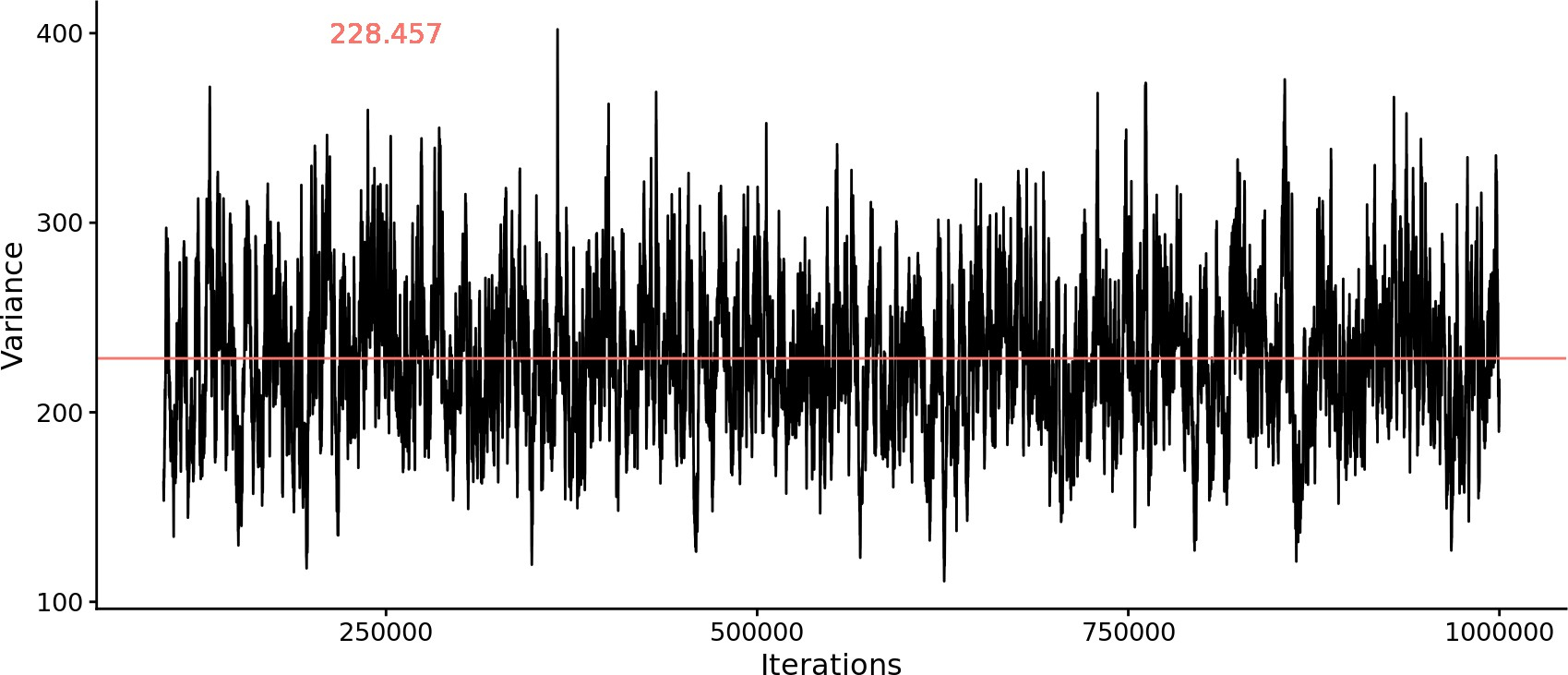

**A**

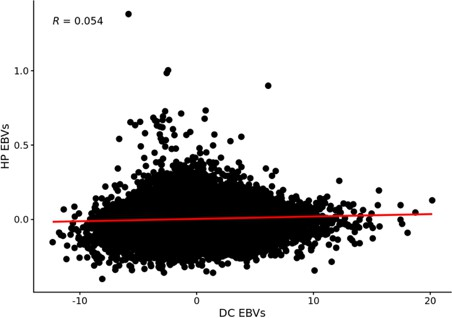

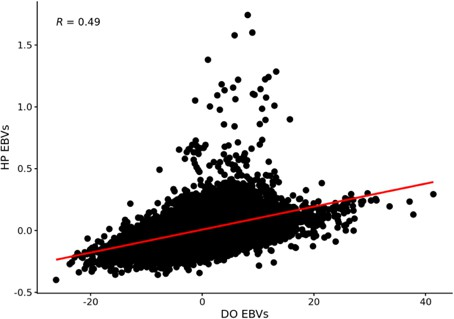

**B**

**A**

**Supplementary Figure 7**. Scatter plots that show the relationship between traits based on the estimated breeding values (A) Heifer Pregnancy and Days to Conception and (B) Heifer Pregnancy and Days Open. The red lines is the regression line while R is the correlation between breeding values.

**D**

**C**

**B**

**A**

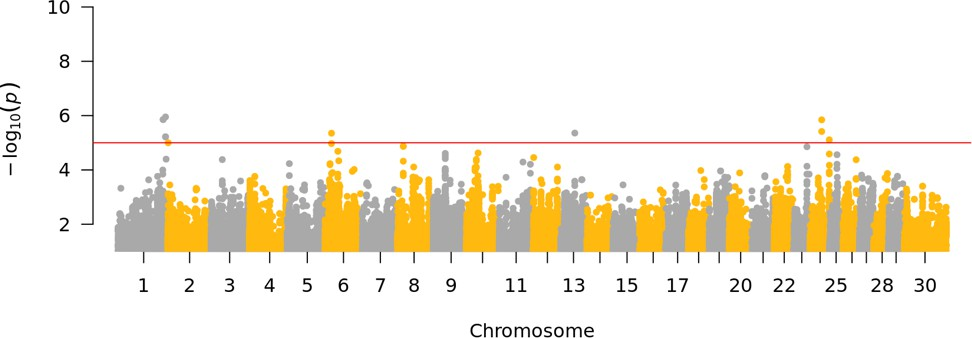

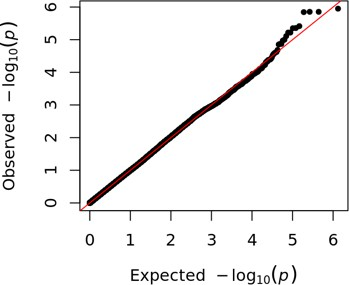

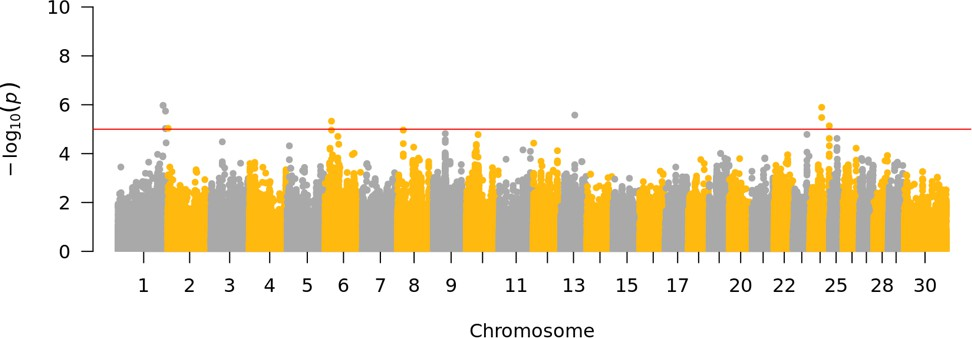

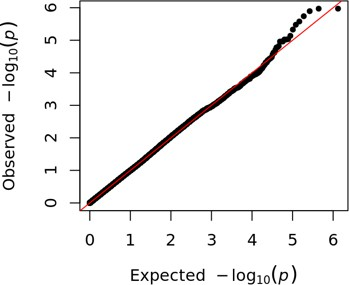

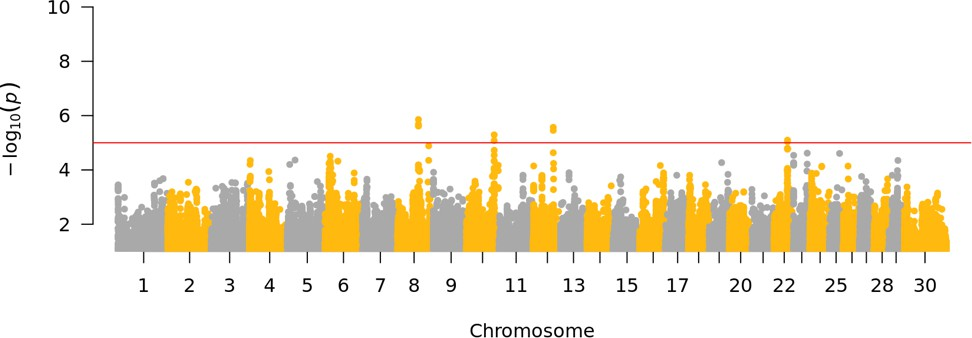

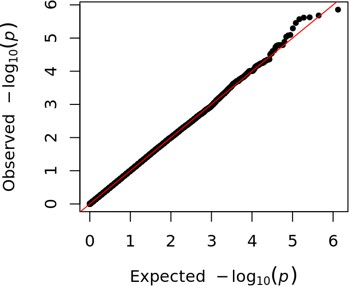

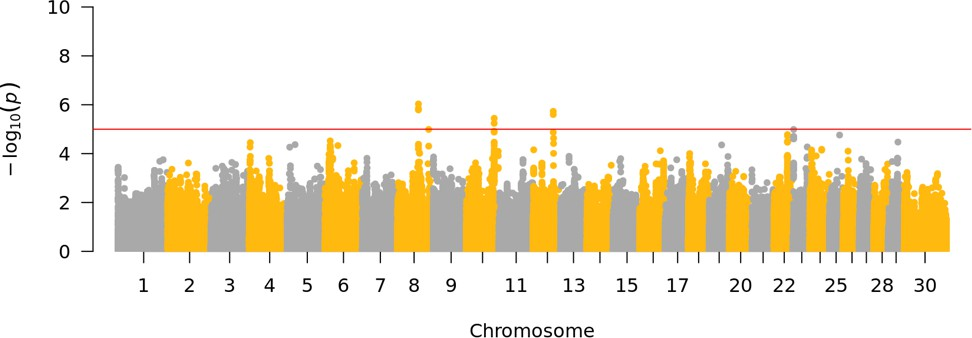

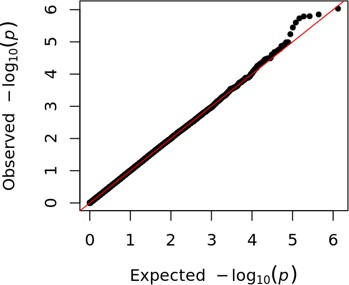

**Supplementary Figure 8**. Manhattan and QQ plots for days to conception from GCTA (A) and GEMMA (B), and Manhattan and QQ plots for Days Open (DO) from GCTA (C) and GEMMA (D). There was a weak association between a few SNPs and both traits (DC - Days to conception and DO - Days Open).

**A**

**C**

**B**

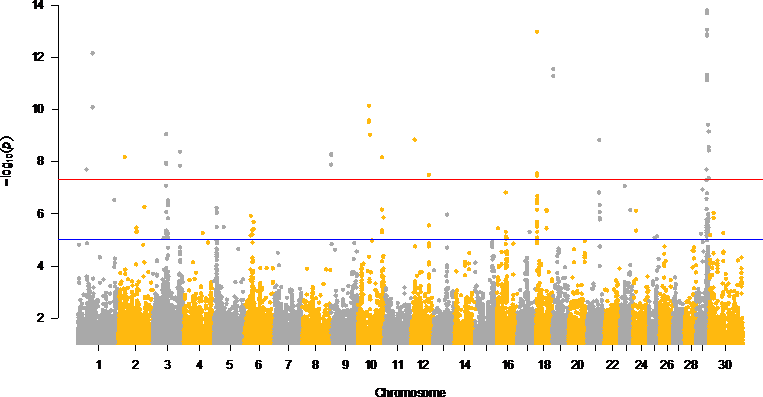

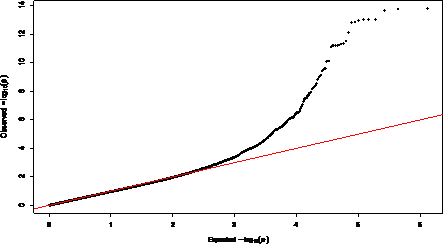

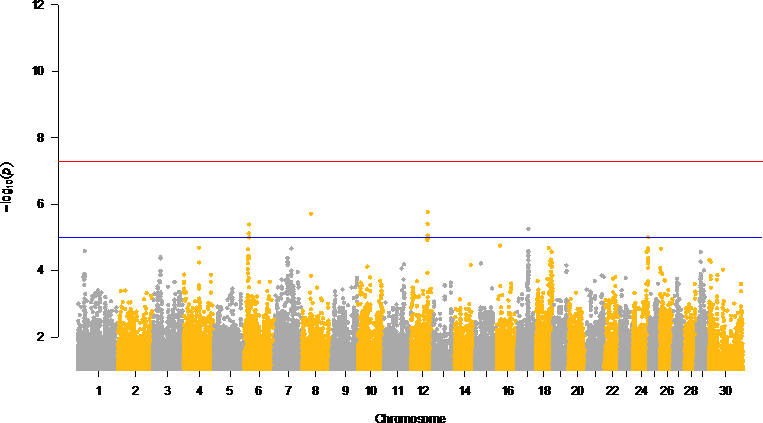

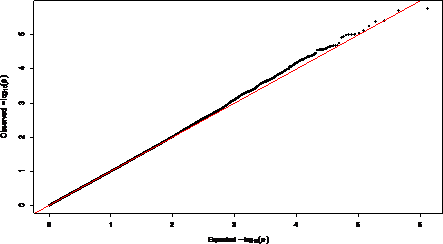

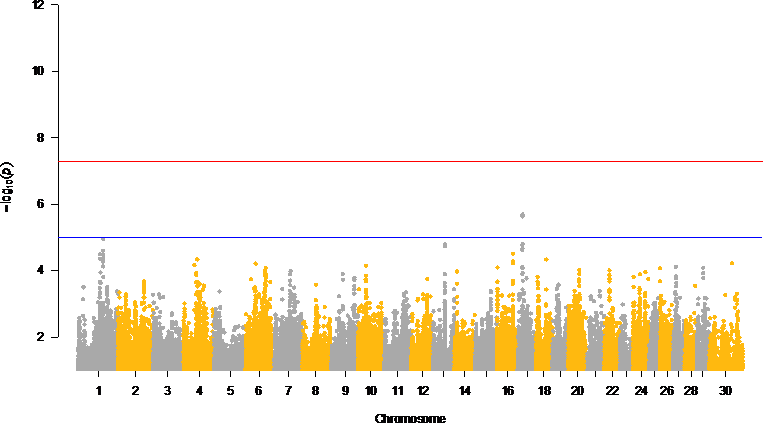

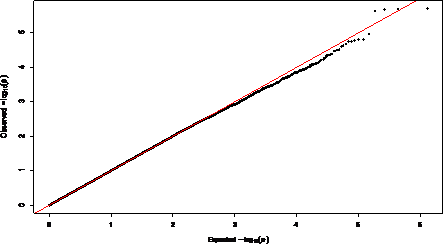

**Supplementary Figure 9.** Manhattan and QQ plots for (A) Heifer Pregnancy, (B) Days to Conception, and (C) Days Open based on de-regressed breeding values in the SNP1101 program. The red line in the Manhattan plots shows the genome-wide significant threshold level adjusted (p-value = 5e-08), and the blue line shows a suggestive significant level (p-value = 1e-05).

**Supplementary Table 1**. Heifer pregnancy GO and KEGG terms from linear models (GCTA & GEMMA)

| Source | Term name | Intersection | P-value |
| --- | --- | --- | --- |
| GO:BP | regulation of metanephros size | PAX2 | 0.03 |
| KEGG | Mucin type O-glycan biosynthesis | GALNT13 | 0.026 |
| KEGG | Other types of O-glycan biosynthesis | GALNT13 | 0.026 |
| KEGG | Taste transduction | SCN3A | 0.031 |

**Supplementary Table 2**. Days to conception GO and KEGG terms from linear models (GCTA & GEMMA)

| source | Term name | Intersection | P-  value |
| --- | --- | --- | --- |
| GO:BP | Negative regulation of peptidase activity | SERPINB12, SERPINB13 | 0.0183 |
| GO:BP | Negative regulation of endopeptidase activity | SERPINB12, SERPINB13 | 0.0183 |
| GO:BP | Hexose phosphate transport | SLC37A1 | 0.0183 |
| GO:BP | Glucose-6-phosphate transport | SLC37A1 | 0.0183 |
| GO:BP | negative regulation of keratinocyte apoptotic process | SERPINB13 | 0.0183 |
| GO:BP | Regulation of keratinocyte apoptotic process | SERPINB13 | 0.0183 |
| GO:BP | Keratinocyte apoptotic process | SERPINB13 | 0.0183 |
| GO:BP | negative regulation of proteolysis | SERPINB12, SERPINB13 | 0.0183 |
| GO:BP | Negative regulation of hydrolase activity | SERPINB12, SERPINB13 | 0.0183 |
| GO:BP | regulation of endopeptidase activity | SERPINB12, SERPINB13 | 0.0216 |
| GO:BP | Phosphate ion transmembrane transport | SLC37A1 | 0.0224 |
| GO:BP | Regulation of peptidase activity | SERPINB12, SERPINB13 | 0.0224 |
| GO:BP | Regulation of postsynaptic neurotransmitter receptor activity | DLGAP1 | 0.0311 |
| GO:BP | Phosphate ion transport | SLC37A1 | 0.0344 |
| GO:BP | Negative regulation of catalytic activity | SERPINB12, SERPINB13 | 0.0344 |
| GO:BP | Regulation of proteolysis | SERPINB12, SERPINB13 | 0.0386 |
| GO:BP | Regulation of molecular function | DLGAP1, SERPINB12, SERPINB13 | 0.0407 |
| GO:BP | Negative regulation of epithelial cell apoptotic process | SERPINB13 | 0.0407 |
| GO:BP | Negative regulation of protein metabolic process | SERPINB12, SERPINB13 | 0.0476 |
| GO:BP | Negative regulation of molecular function | SERPINB12, SERPINB13 | 0.0476 |
| GO:BP | Regulation of neurotransmitter receptor activity | DLGAP1 | 0.0476 |
| GO:BP | Negative regulation of cellular protein metabolic process | SERPINB12, SERPINB13 | 0.0476 |
| GO:BP | Regulation of epithelial cell apoptotic process | SERPINB13 | 0.0476 |
| GO:BP | Regulation of hydrolase activity | SERPINB12, SERPINB13 | 0.0476 |
| KEGG | Glutamatergic synapse | DLGAP1 | 0.0264 |

**Supplementary Table 3**. Days Open KEGG terms from linear models (GCTA & GEMMA)

| Source | Term name | Intersection | p-value |
| --- | --- | --- | --- |
| KEGG | Signaling pathways regulating pluripotency of stem cells | ESRRB | 0.0341 |

**Supplementary Table 4**. Genes from de-regressed EBV GWAS for heifer pregnancy. **Chr** is the chromosome number on which the gene is located, and **n** is the number of genes based on the found significant SNPs.

| **Symbol** | **Chr** | **n** |
| --- | --- | --- |
| ABCG2 | 6 | 2 |
| ABHD12B | 10 | 1 |
| ACADL | 2 | 2 |
| ACSS3 | 5 | 2 |
| ANKRD2 | 26 | 2 |
| ARL 2.00 | 29 | 4 |
| BLNK | 26 | 1 |
| BRSK2 | 29 | 1 |
| BSCL2 | 29 | 4 |
| C16H1orf105 | 16 | 2 |
| C1H3orf52 | 1 | 4 |
| C9H6orf118 | 9 | 2 |
| CADM2 | 1 | 1 |
| CARS | 29 | 4 |
| CCDC87 | 29 | 2 |
| CCS | 29 | 2 |
| CDON | 29 | 2 |
| CFAP221 | 2 | 2 |
| CHCHD3 | 4 | 2 |
| CLIC5 | 23 | 2 |
| DNTT | 26 | 2 |
| EDEM3 | 16 | 2 |
| EMCN | 6 | 2 |
| ENOX1 | 12 | 1 |
| FAM13A | 6 | 2 |
| FAU | 29 | 12 |
| FGF4 | 29 | 2 |
| FOXN3 | 10 | 2 |
| GCSAM | 1 | 3 |
| GNG3 | 29 | 4 |
| GRID2 | 6 | 3 |
| HASPIN | 19 | 2 |
| HNRNPUL2 | 29 | 4 |
| HOGA1 | 26 | 2 |
| HRH3 | 13 | 2 |
| IGSF22 | 29 | 1 |
| IPCEF1 | 9 | 2 |
| ITGAE | 19 | 8 |
| LDLRAD3 | 15 | 8 |
| LOC101905630 | 16 | 1 |
| LOC104976302 | 29 | 1 |
| LOC112441815 | 16 | 1 |
| LOC112442624 | 19 | 1 |
| LOC112444883 | 29 | 1 |
| LOC112444917 | 29 | 1 |
| LOC112444918 | 29 | 2 |
| LOC112449531 | 14 | 1 |
| LOC510798 | 29 | 1 |
| LOC519202 | 29 | 1 |
| LOC522784 | 29 | 1 |
| LOC526067 | 29 | 1 |
| LOC528168 | 29 | 1 |
| LOC784305 | 12 | 2 |
| LRFN5 | 21 | 2 |
| LRMDA | 28 | 1 |
| LRRC8D | 3 | 2 |
| LRRN4CL | 29 | 2 |
| LSM14B | 13 | 4 |
| LTO1 | 29 | 1 |
| MRPL49 | 29 | 14 |
| MTG2 | 13 | 2 |
| MTTP | 6 | 2 |
| MYO3B | 2 | 2 |
| NAALADL1 | 29 | 10 |
| NADSYN1 | 29 | 8 |
| NIN | 10 | 2 |
| NRG3 | 28 | 4 |
| NRXN2 | 29 | 4 |
| NXF1 | 29 | 2 |
| OR7E24 | 7 | 1 |
| ORAOV1 | 29 | 1 |
| OXR1 | 14 | 2 |
| PACS1 | 29 | 2 |
| PIGC | 16 | 2 |
| PPFIA2 | 5 | 20 |
| PPHLN1 | 5 | 2 |
| PPM1K | 6 | 2 |
| PRKACB | 3 | 4 |
| PSMA7 | 13 | 6 |
| PTPN5 | 29 | 2 |
| RF00004 | 3 | 1 |
| RF00026 | 9 | 2 |
| RF00026 | 23 | 1 |
| SAC3D1 | 29 | 12 |
| SEMA5A | 20 | 4 |
| SHANK2 | 29 | 12 |
| SLC22A10 | 29 | 4 |
| SLC22A12 | 29 | 1 |
| SLC22A9 | 29 | 4 |
| SNX15 | 29 | 16 |
| SPTY2D1 | 29 | 4 |
| SPTY2D1OS | 29 | 1 |
| SS18L1 | 13 | 6 |
| STX5 | 29 | 2 |
| SYVN1 | 29 | 14 |
| TM7SF2 | 29 | 10 |
| TNRC6A | 25 | 2 |
| TOLLIP | 29 | 2 |
| TRNAE-UUC | 2 | 2 |
| TRNAE-UUC | 29 | 1 |
| TTLL7 | 3 | 8 |
| UBTD1 | 26 | 2 |
| UNC13C | 10 | 2 |
| USH2A | 16 | 2 |
| VPS13D | 16 | 6 |
| VPS51 | 29 | 4 |
| WWOX | 18 | 52 |
| ZBTB21 | 1 | 2 |
| ZNF326 | 3 | 2 |
| ZNF507 | 18 | 8 |
| ZNHIT2 | 29 | 10 |

| **Symbol** | **Chr** | **n** |
| --- | --- | --- |
| **LEF1** | 6 | 2 |
| **LSM14B** | 13 | 2 |
| **NPNT** | 6 | 2 |
| **PSMA7** | 13 | 2 |
| **TIFA** | 6 | 2 |

**Supplementary Table 5**. Genes from de-regressed EBV GWAS for Days open. Chr is the chromosome number on which the gene is located, and n is the number of genes based on the found significant SNPs.
